# ProxiMate: A sensitive and user-friendly tool for statistical scoring of proximity labeling mass spectrometry data

**DOI:** 10.64898/2026.12.04.771469

**Authors:** Isaac B. Plutzer, Dhaval P. Bhatt, Regan Williamson, Emily M. Wilkerson, Dennis Goldfarb, Michael B. Major

## Abstract

Proximity proteomics captures spatial and temporal protein neighborhoods, including low-abundance and transient interactions often missed by affinity purification. The most widely used scoring methods for protein interaction and proximity data are SAINT and CompPASS. However, neither is optimized for intensity-based quantification: SAINT does not robustly impute missing values, and CompPASS lacks FDR-based thresholding. Here, we address these weaknesses by implementing an accelerated failure time model for prey-specific imputation of missing values in SAINT and a permutation-based FDR framework for the CompPASS WD-score. We present ProxiMate: software that facilitates the use and integration of these scoring tools with bioinformatic network annotation and visualization. Using the Human Cell Map proximity dataset as a benchmark alongside KRAS and PCM1 as case studies, we show that the enhanced versions of SAINT and CompPASS capture complementary evidence of an interaction. ProxiMate enables the stand-alone use or integration of these scores, thus improving the sensitivity for low-abundance interactors and enrichment of known interactions. ProxiMate provides quality control, bait comparison, enrichment analysis, and Cytoscape network visualization of proximity data, and is distributed as a Docker image with an interactive GUI and a local Model Context Protocol (MCP) server for AI agent-based workflows.

## Introduction

Cells depend on protein-protein interactions to carry out nearly every biological process, and disruptions in these interactions or their dynamics contribute to aging and disease. Protein interactions vary in stoichiometry and affinity, ranging from stable nanomolar complexes to transient contacts.^1–3^ Mapping the spatial organization and dynamics of proteins is essential to defining their function in health and disease. Detailed knowledge of protein-protein interaction (PPI) networks and how these networks contribute to disease-associated processes is also increasingly important for new therapeutic strategies that target PPIs, such as molecular glues and PROTACs.^4–6^

A variety of experimental approaches are used to map PPIs,^7^ including various immuno- and affinity-purification strategies coupled to mass spectrometry (MS) and binary assays such as yeast two-hybrid. Though powerful, each of these approaches is biased in how it samples the interactome. Affinity purification-based methods recover biochemically stable complexes but systematically lose weak interactors during lysis and washing.^8,9^ Post-lysis artifacts, where non-physiological interactions form within the lysate, also pose challenges. Binary assays report direct interactions outside their native cellular context, increasing false positive rates.^8^ These technologies often fail to capture low-affinity, transient interactions central to cell signaling and the assembly of subcellular structures, including kinase-substrate relationships and biomolecular condensates.^10^ Live-cell proximity labeling addresses this gap by tagging proteins within 30–50 nm of the protein of interest, recovering proximal interactions that occur during labeling but do not persist or survive through harsh lysis conditions.^11^ Coupled with advances in quantitative mass spectrometry, proximity labeling has become a powerful tool for resolving the spatial organization and dynamics of the protein interaction network within the cell.^12^

Proximity labeling involves the attachment of a promiscuous labeling enzyme—such as an engineered biotin ligase (BioID, TurboID, miniTurbo) or an engineered ascorbate peroxidase (APEX/APEX2)—to a ‘bait’ protein of interest.^13–16^ Following administration of a biotin labeling reagent to cells, tissues or organisms expressing the ligase-bait fusion protein, the labeling enzyme releases short-lived reactive intermediates, irreversibly modifying nearby ‘prey’ proteins. Biotinylated prey proteins are then enriched using streptavidin under stringent conditions, followed by identification and quantification by bottom-up MS.^17^ Because labeling occurs in live cells, this approach minimizes post-lysis artifacts and preserves native subcellular context.^18,19^ With minute-scale labeling enzymes such as APEX and TurboID, the timing and duration of labeling can also be controlled to resolve network dynamics.^14^

Assigning statistical significance to discovered proximal prey proteins remains a significant challenge. In practice, proximity labeling experiments are typically used in one of two ways: either to compare the same bait under different conditions (e.g., a drug treatment) or to identify prey proteins associated with a specific bait. The first case is straightforward and can be evaluated using standard differential abundance methods such as fold-change with a t-statistic between groups. The second case is more complex because the question is whether a prey protein is present at a level greater than would be expected from a control bait. Since every protein in the cell is proximal to other proteins, the identity, subcellular localization, spatial dynamics, and expression level of the control(s) have dramatic impacts on defining the null hypothesis. Additionally, quantitative approaches such as fold-change and t-statistics are challenged by missing values in the data. Loss of relevant interactions due to data missingness can be especially problematic for the weak, transient, or sub-stoichiometric interactions that proximity labeling is uniquely suited to detect.

State-of-the-art scoring methods for inferring high-confidence interacting proteins include CompPASS^20,21^ and SAINT,^22–25^ among others.^9,26–29^ Both approaches were designed for affinity purification-mass spectrometry (AP-MS) studies, and each has limitations. Earlier work found that these diverging scoring strategies yield complementary classification accuracy, which motivates the combined use of these scores.^30^ CompPASS makes comparisons across large datasets by assessing the relative intensity of an interaction and the uniqueness and reproducibility of that identification but does not utilize a probability model, making false discovery rate (FDR) control and thus transferability across experiments difficult. In contrast, SAINT provides FDR control by modeling the probability of a bona fide interaction based on estimated distributions of protein intensities observed with a bait and matched controls. SAINT encounters issues with missing values. Failure to properly score these PPIs, which often include important signaling molecules, transcription factors, and epigenetic regulators, limits the biological impact of proximity labeling. While intensity-based scoring using SAINT and CompPASS is possible, both were originally designed for spectral counts and are not optimized for intensity-based quantification. Advancements in data-independent acquisition (DIA) strategies create opportunities for more quantitative and sensitive proximity labeling studies but require downstream scoring strategies that fully exploit intensity-based measurements.

Missing values impact both CompPASS and SAINT and arise from two partially overlapping sources: data that are missing at random (MAR) from stochastic identification of peptides as part of data acquisition or search and data that are missing not at random (MNAR) due to left censoring of low-intensity peptides near the instrument’s limit of detection (LOD).^31,32^ In complex samples, abundant peptides are less likely to be MAR because they have a high probability of being isolated for fragmentation in the case of data-dependent acquisition (DDA) or because their fragment ions have high signal in DIA. Conversely, low-abundance peptides below the LOD are unlikely to be identified. CompPASS incorporates missingness by penalizing proteins that are not unique (identified in many different pulldowns) and not reproducible (not consistently identified in replicates of the same pulldown). SAINT takes a different approach for preys that are identified in experimental runs but not in controls. For these preys, it imputes a single control intensity, calculated by averaging the intensities observed in control runs for preys missing from at least one control run. This global value is then used to estimate a control intensity distribution. As a result, low-abundance prey proteins that are absent in controls but are near the imputed value in experimental runs get penalized the most. SAINTq, a modified version that utilizes continuous signal intensities, applies a similar strategy and carries the same limitation, imputing 90% of the lowest observed intensity across all prey proteins in each control run.^24^

Here, we present ProxiMate, an open-source and user-friendly software designed to be an all-in-one program for analyzing proximity labeling and AP-MS data that integrates scoring, filtering, data quality evaluation, network generation, and annotation with protein sequence features, gene ontology (GO) terms, and protein complexes (Figure 1). ProxiMate implements the accelerated failure time (AFT) model to impute prey-specific intensity values for use in SAINT and provides new FDR control for the CompPASS WD-score. An FDR for the WD-score (WDFDR) puts this score on the same statistical footing as SAINT, enabling datasets to be thresholded on both scores independently. We show that this independent thresholding approach enriches known interactions more than either score alone. Benchmarking against the Human Cell Map (HCM) dataset,^12^ we found that prey-specific imputation expands proximity networks and recovers more known interactions, driven by improved sensitivity for low-abundance interactors that conventional global imputation discards.

**Figure 1:**
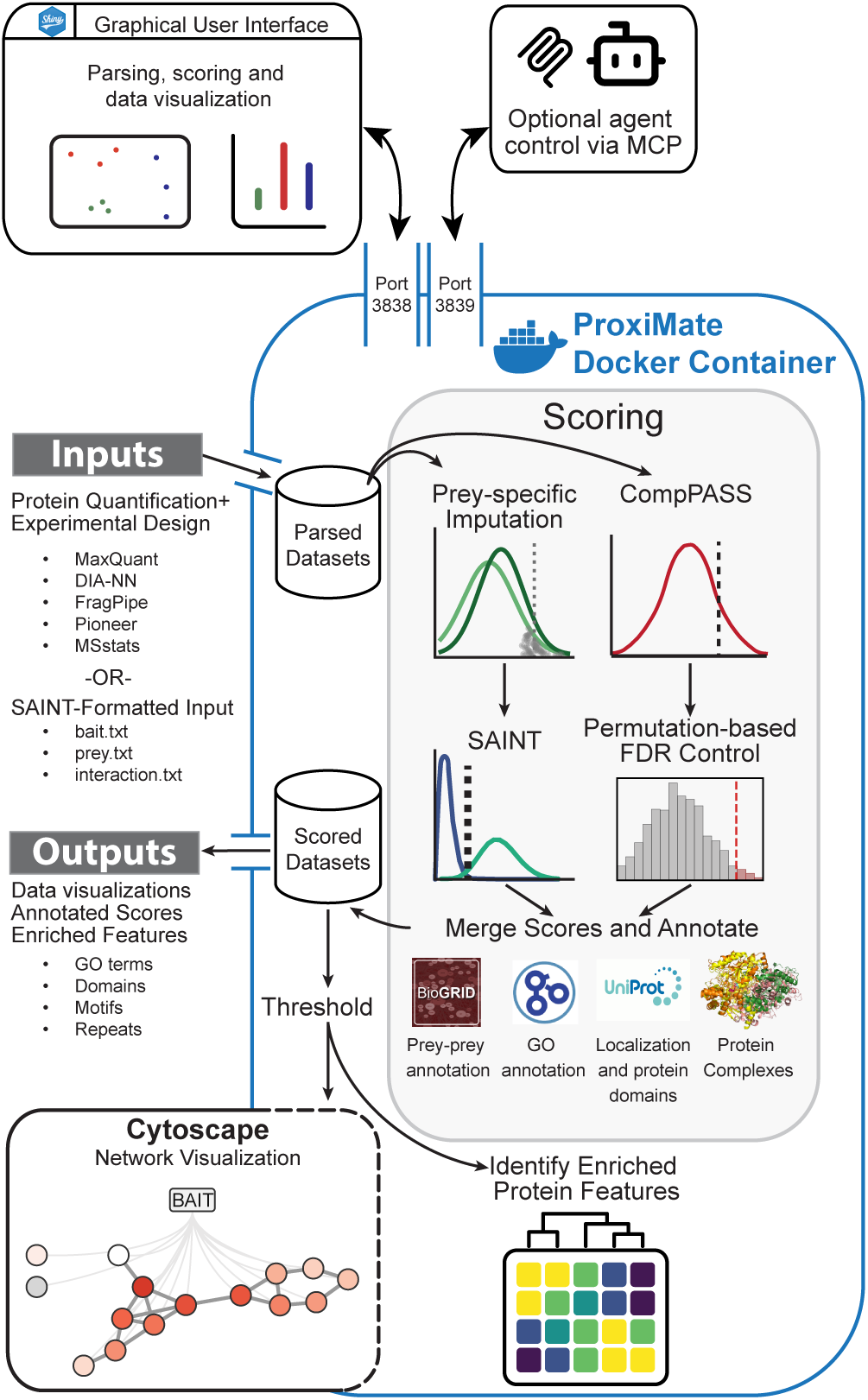
ProxiMate integrates statistical scoring of proximity labeling data with downstream annotation, enrichment analysis and network visualization. ProxiMate runs as a single Docker container supporting a GUI frontend, a command-line pipeline, and Model Context Protocol (MCP) for agent-based workflows. Inputs are protein-level data from a variety of supported search engines; alternatively, users can supply SAINT-formatted bait, prey, and interaction files. Parsed datasets are scored in two parallel branches. In the first, data are scored with SAINTexpress with the option of imputing prey-specific control intensities. In the second, CompPASS WD-scores are calculated and assigned a permutation-based false discovery rate (WDFDR). Scores are then merged and annotated with a variety of features from BioGRID, UniProt, CORUM, and HPA. Scored datasets can be filtered within the ProxiMate GUI based on one or more scores. Filtered interactions can be tested for enriched features from database annotations, compared across baits, and visualized as networks in Cytoscape.

## Materials and Methods

### Prey-specific Imputation Using the Accelerated Failure Time Model

SAINT’s ‘default’ approach for handling missing prey proteins in controls is to impute a constant intensity from the mean of observed control log-intensities from preys with at least one missing control.^25^ As a result, this can overestimate the intensity in cases where prey proteins are not observed within control experiments. Because the same imputed value is applied uniformly to all prey proteins, low-abundance preys rarely pass statistical significance testing by SAINT. For SAINT’s semi-supervised mixture model built on comparing each prey’s intensity to a control distribution, the most direct intervention to improve scoring was to impute a prey-specific control value. We imputed prey-specific intensity values for SAINTexpress in cases where all control values for a given prey were missing using an implementation of the AFT model:^33–36^

Let *Y_ij_* be the log-intensity of protein *i* in sample *j*. The goal was to fit a normal distribution to both the observed and unobserved intensities for each protein to estimate a protein-specific mean *µ_i_* and standard deviation *σ_i_*. Let *W_ij_* be a missingness indicator where *W_ij_* = 0 if protein *i* was detected in sample *j* and *W_ij_* = 1 if it was unobserved. For maximum likelihood parameter estimation, we set the LOD *c_i_* to the minimum observed non-self-interaction intensity (Supplementary Methods S2). We considered two separate sources of missingness: completely random missingness where all protein detections had equal probability of being unobserved, parametrized by *π*, and non-random missingness where protein detections were unobserved because the intensity was below the LOD.

We evaluated two models: 1) a 1-component model where all missingness is assumed to be non-random (1-component AFT imputation) and determined by the protein’s abundance and LOD and 2) a 2-component model that incorporated the completely random source of protein detection (2-component AFT imputation).

For the 1-component model, the probability of a missing protein in each sample could be defined as the cumulative distribution function (CDF, Φ) of the protein’s distribution evaluated at its LOD:

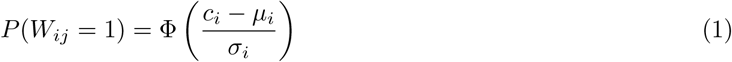

By incorporating the probability density function (PDF, *ϕ*) and Jacobian for observed intensities, we defined the likelihood contribution for a single observation:

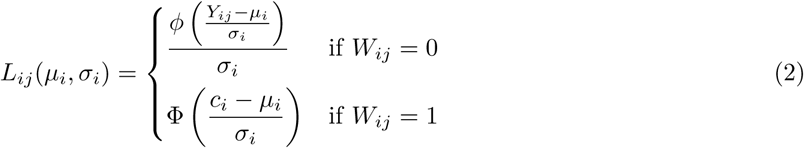

and the full likelihood function for each protein incorporating likelihood contributions from *n* samples:

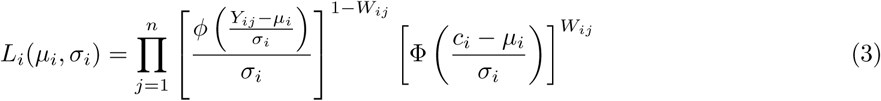

For the 2-component model, we assumed that a protein could be missing either at random or because of left-censoring. We therefore incorporated the random missingness parameter *π* into the probability of a missing protein:

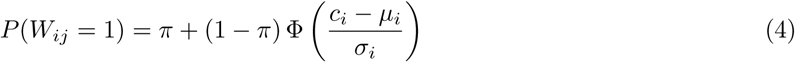

This yielded a new likelihood contribution for the 2-component model:

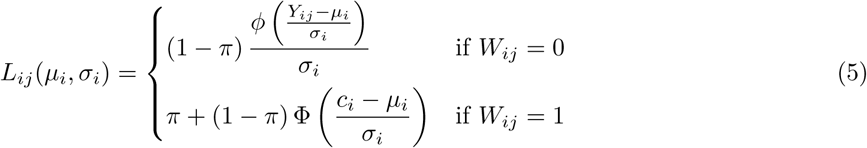

and full likelihood for the 2-component model:

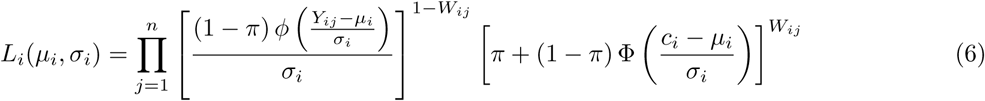

To obtain imputed values for SAINT scoring, each prey’s log-transformed intensity data were used to minimize the negative log-likelihood function to find optimal values for *µ_i_* and *σ_i_*. Once a distribution was fit for each prey, the mean parameter was passed to a custom version of SAINT within ProxiMate (Supplementary Methods S4) to use in place of the global imputed value as a prey-specific imputed value.

### Permutation-based False Discovery Rate for CompPASS WD-Score

The Weighted D-score (WD-score) of CompPASS is a previously established method for scoring AP-MS data that leverages large datasets to incorporate information contained in the reproducibility and specificity of a prey identification.^20^ Since the distribution of the WD-score varies significantly across preys and baits, we calculated a permutation-based empirical p-value and Benjamini-Hochberg adjusted q-value for the WD-score so that datasets could be uniformly thresholded, analogous to permutation procedures proposed for other AP-MS scores.^37^

Briefly, WD-scores for every bait-prey pair were calculated as previously described.^20^ Then, random permutations of the dataset were generated by permuting prey intensities or spectral counts across experiments to preserve prey-specific variability. WD-scores were calculated for each permutation, and a p-value was calculated by counting the percentage of iterations where the permuted WD-score for a given bait-prey pair exceeded the observed WD-score. Q-values were then calculated using the Benjamini-Hochberg procedure.^38^

### ProxiMate Implementation

ProxiMate is distributed as a Docker image that combines Python 3.12, unmodified and custom versions of SAINTexpress v3.6.3, CompPASS Python code, and annotation databases for the human, mouse, and yeast proteomes. The container serves both the graphical user interface (GUI) and a Model Context Protocol (MCP) server and can be mounted to a local directory for storing data. A command line interface runs the full pipeline non-interactively. Search engine and MSstats outputs are converted to a MaxQuant-style proteinGroups table, with reverse/decoy hits, contaminants, and proteins identified only by site or only in control runs removed before scoring. Supported inputs, scoring options, and outputs are described in Supplementary Methods S8.

### HCM Dataset

Raw data were downloaded from the MassIVE repository noted in the Data Availability section and re-searched against the UniProtKB/Swiss-Prot human reference proteome with isoforms excluded (downloaded September 13, 2025) in MaxQuant^39^ (version 2.6.2.0) to obtain label-free quantification (LFQ) data using the following search parameters: default LFQ MS2 settings, specific tryptic digestion with up to 2 missed cleavages, variable N-terminal acetylation and methionine oxidation, and match between runs turned off. Protein intensities and LFQ-normalized protein intensities were scored with the ProxiMate GUI using default SAINTexpress, and SAINTexpress with 1- and 2-component AFT imputation (experimental design in Table S1).

### Databases and Annotations

*The BioGRID database* (release 5.0.263, retrieved November 19, 2026) provides a repository of published PPIs.^40^ PPIs from the BioGRID database were filtered to retain only human-human interactions supported by ‘physical’ experimental data. Interactions also present in BioGRID’s Multi-Validated Physical dataset were annotated as ‘multivalidated’ throughout the manuscript. Interactions were then grouped by UniProt accession pairs to aggregate unique interaction pairs, concatenating experimental methods, author names, and PubMed IDs. After SAINT and CompPASS scoring, these summarized data were merged with scored interactions using the bait UniProt ID and the first UniProt ID for prey protein groups. For all benchmarking in this manuscript, evidence from ‘Proximity Label-MS’, which includes HCM, was removed to avoid circularity. Interactions were annotated as multivalidated only if the remaining evidence included at least two publications or two experimental systems. Importantly, while the multivalidated label represents known interactions with the highest confidence, it is an incomplete ground truth: a pair lacking the label is not necessarily a false positive. Novel interactions will lack the label.

*UniProt Annotations* (retrieved November 19, 2026) for reviewed (Swiss-Prot) human proteins were downloaded for the following fields: Entry (UniProt accession), Gene Names, Subcellular location [CC], Gene Ontology (cellular component), Gene Ontology (biological process), Gene Ontology (molecular function), Region, Repeat, Compositional bias, and Domains.^41^ These annotations were processed to extract the primary subcellular location (first listed location). Single locations appearing only once in the dataset were filtered to reduce noise from rare annotations. GO terms were cleaned to separate accession IDs and reformatted as lists.

*Human Protein Atlas (HPA)* subcellular localization annotations (retrieved November 19, 2026) were merged into scored data using gene name matching.^42^ If no direct matches were present, UniProt ‘Gene names’ were searched for alternative gene names or gene synonyms present in HPA.

*The Comprehensive Resource of Mammalian Protein Complexes (CORUM)* dataset of protein complexes (retrieved March 20, 2026) was used to annotate complexes associated with prey proteins.^43^ Complexes associated with the prey UniProt ID were merged with the scored data.

*Gene Ontology Semantic Similarity* was calculated for each bait-prey interaction to evaluate functional similarity using the GOGO algorithm.^44^ GO cellular component terms were extracted for both bait and prey proteins and processed to calculate a similarity score. Cellular Component Ontology (CCO) scores were merged back into the scored data to annotate the similarity of bait and prey cellular localization annotations.

### Enrichment Analysis of Protein Annotations

For each annotation field, a hypergeometric test was performed to assess the frequency of each annotation using preys passing user-specified score thresholds (foreground) compared against all preys detected in the experiment (background). FDR correction was applied independently for each feature type (GO CC, Domains, Motifs, etc.) using the Benjamini-Hochberg procedure.^38^ An enrichment score for each feature was calculated by dividing the proportion of preys with the feature in the foreground by the proportion of preys with the feature in the background. This score represents how many times more frequently the feature appears in the foreground compared to the background. Results were filtered to remove rare features (must appear in at least 5 proteins in the background and 2 proteins in the foreground).

## Results

### Overview of ProxiMate

ProxiMate is an open-source and user-friendly software that provides robust analysis tools for proximity labeling and AP-MS data, including probabilistic scoring, filtering, annotation, enrichment analysis, and network visualization via graphical and command-line interfaces, along with MCP integration for agent-based workflows (Figure 1). Users can apply SAINT with prey-specific AFT imputation, CompPASS with permutation-based FDR, or integrated scoring approaches that threshold on both to produce smaller networks with high enrichment for known interactions. Default SAINT and CompPASS scoring is also offered. Scored interactions are merged with select data from four biological databases (UniProt, HPA, CORUM, BioGRID) for functional annotation and validation. ProxiMate performs statistical over-representation analysis to identify enriched ontologies and biological insights among high-confidence proximal hits for each bait. Interactive network visualization and thresholding tools support the use of positive controls to define parameters that yield high-contrast interactomes with the expected biological features. ProxiMate is distributed as a Docker image with GUI and command-line interfaces, and its instructions, tutorials, and source code are available at github.com/plutzer/proximate.

### Prey-specific Imputation Improves Detection of Low-abundance PPIs

To benchmark ProxiMate, we turned to HCM, a BioID-based dataset containing a diverse set of 191 baits expressed in HEK293 cells.^12^ The HCM dataset was scored with SAINTexpress within ProxiMate using both the 1-component and 2-component AFT imputation frameworks as well as default (no AFT imputation) (Table S2). With these frameworks, each prey’s observed intensities and missing values are used to fit a log-normal distribution, with the mean serving as the SAINT control intensity when the prey is missing in all controls (Figure 2A). High-confidence proximal proteins were defined by a SAINT Score *≥* 0.9 and Bayesian FDR (BFDR) *≤* 0.05 (SAINT filter), either alone or combined with a WDFDR *≤* 0.05 (SAINT + WDFDR filter). Imputation expanded the size of proximity networks, with the mean network size increasing from 36.77 prey proteins with the default method to 97.07 and 94.54 preys with 1-component and 2-component AFT imputation, respectively (Table 1). These expanded networks recall about 1.6 times as many multivalidated interactions in the BioGRID database,^40^ while remaining enriched for multivalidated interactions, at the cost of some specificity (Table 1). Combining SAINT and WDFDR thresholding provided similar increases in multivalidated recall when using either 1- or 2-component AFT imputation and yielded smaller, more enriched networks (Table 1).

**Figure 2:**
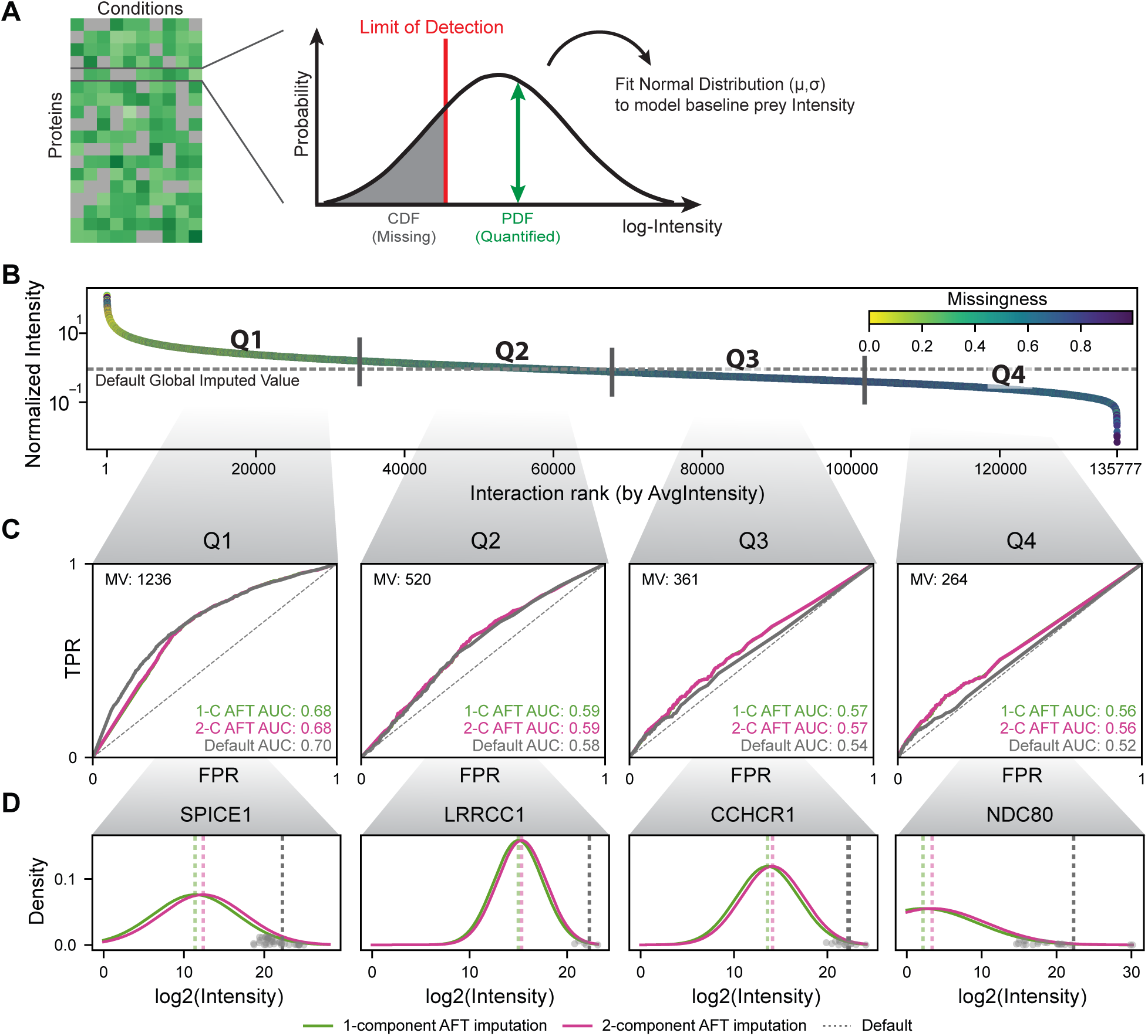
Prey-specific imputation using the AFT model increases SAINT scoring sensitivity for low-abundance proteins. **A)** Protein intensities and missing values are used to fit a log-normal distribution, with the mean (*µ*) used for the SAINT control intensity when the protein is missing in all controls. **B)** SAINT-normalized average LFQ intensities for each bait-prey interaction from the HCM dataset colored according to the fraction of runs in which the prey was missing and binned into intensity quartiles. The global imputed value for default SAINT is shown as a dashed gray line. **C)** ROC curves, true positive rate (TPR) vs. false positive rate (FPR) for each quartile of prey proteins scored against BioGRID multivalidated (MV) entries. AUC for each method is listed along with the number of multivalidated bait-prey pairs in this quartile. **D)** Distribution of observed protein intensities (gray circles) and the modeled distributions of multivalidated interactors of PCM1 (SPICE1, LRRCC1, CCHCR1, NDC80) from each quartile. Dashed lines indicate the default global imputed value (gray) and imputed values with 1-component (green) and 2-component (pink) AFT imputation.

**Table 1:** Evaluating recall and enrichment of the HCM dataset scored with SAINT using various imputation strategies. Enrichment is the multivalidated fraction of passing pairs divided by the multivalidated fraction of all detected pairs, pooled over all baits.

| Method | Filter | Mean network size | Multivalidated recall | Enrichment | Added hits enrichment | SAINT AUC |
|---|---|---|---|---|---|---|
| Default | SAINT | 36.77 | 0.230 | 4.45 |  | 0.690 |
| 1-comp | SAINT | 97.07 | 0.365 | 2.67 | 1.58 | 0.681 |
| 2-comp | SAINT | 94.54 | 0.362 | 2.72 | 1.63 | 0.683 |
| Default | SAINT + WDFDR | 3.93 | 0.053 | 9.64 |  |  |
| 1-comp | SAINT + WDFDR | 11.66 | 0.105 | 6.37 | 4.71 |  |
| 2-comp | SAINT + WDFDR | 11.22 | 0.102 | 6.49 | 4.81 |  |

To determine whether these imputation approaches differentially impact scoring for low-abundance interactors, we divided the scored dataset into quartiles based on prey intensity (Figure 2B). Notably, for the lower two quartiles, nearly all prey average intensities fall below SAINT’s default global imputed value (dashed gray line), meaning that preys missing from controls receive low SAINT scores with default scoring. Receiver operating characteristic (ROC) analysis was used to evaluate the sensitivity and specificity of the SAINT Score using default and both AFT imputation methods (Figure 2C). For bait-prey combinations with high and mid intensity (Q1 and Q2), the default and AFT-based imputation approaches performed similarly. At lower intensity (Q3), both AFT-based imputation approaches outperformed the default method as quantified by the area under the ROC curve (AUC). This difference was most pronounced for the lowest quartile (Q4).

To demonstrate the fit of the log-normal distribution on known interactions, we plotted the fit for four proteins, one from each quartile of prey intensities, previously reported to interact with PCM1 by affinity purification or two-hybrid screens:^45–49^ SPICE1, LRRCC1, CCHCR1, and NDC80 (Figure 2D). The log-normal distribution fits using both the 1- and 2-component models are shown. None of these proteins was identified as a proximal interactor with default SAINTexpress scoring, but all were detected with prey-specific imputation. These proteins were not detected in any controls in the HCM dataset, demonstrating how the imputed value directly contributes to the increased SAINT Score. With default scoring, CCHCR1 and NDC80 fall below the global imputed value and receive a SAINT Score of 0. Prey-specific imputation also raises some scores indirectly, since SAINT fits its prior probability of a true interaction across all preys. Despite the two AFT imputation models producing slightly different mean parameters for each prey (Figure 2D), we found that this had a minimal impact on SAINT scores and that both methods performed similarly on dataset-wide benchmarks. This indicates that modeling MNAR missingness in a prey-specific manner is sufficient to improve recall at lower intensities, and that other approaches not tested here that impute missing values in a prey-specific manner may perform similarly. Because of the similarity of the two approaches, subsequent analyses in this manuscript use the more comprehensive 2-component model.

### Permutation-based FDR for CompPASS WD-Score Improves Thresholding

In contrast to SAINT, which uses designated control pulldowns as a model of the null hypothesis, the WD-score enables a comparison of a particular interaction against the rest of the data. The score quantitatively captures an effect size in terms of the intensity, uniqueness, and reproducibility of a given prey. However, the probability that an equally extreme WD-score could arise by chance under the null hypothesis is not captured.

To address this, we calculated p-values for the WD-score using a permutation-based approach to resample data from the original data matrix (Figure 3A, Materials and Methods). Permuted WD-scores are overall lower than WD-scores from the original data, with a unimodal distribution (Figure 3B). Since WD-score distributions vary considerably across baits (Figure 3C, Figure S1A), evaluating each observed WD-score against a permuted distribution allows thresholding based on WD-score significance. As expected, unadjusted p-values from this procedure were approximately uniformly distributed for non-interacting pairs (SAINT Score = 0), whereas the distribution of p-values for known interacting pairs trended toward lower p-values (Figure S1B). After adjusting p-values for multiple comparisons using the Benjamini-Hochberg procedure,^38^ the proportion and enrichment of non-multivalidated interactions were evaluated at various WDFDR bins (Figure 3D, 3E). Confidence intervals for proportions were calculated using the Wilson score interval.^50^ At increasingly stringent (lower) WDFDR cutoffs, the non-multivalidated rate decreases monotonically while the enrichment increases. To test how the number of permutations affects this metric, we re-scored the dataset with five different randomization seeds each using increasing numbers of permutations. The number of significant hits stabilizes at roughly 1000 permutations and therefore we recommend scoring data with at least 1000 permutations (Figure S1C).

**Figure 3:**
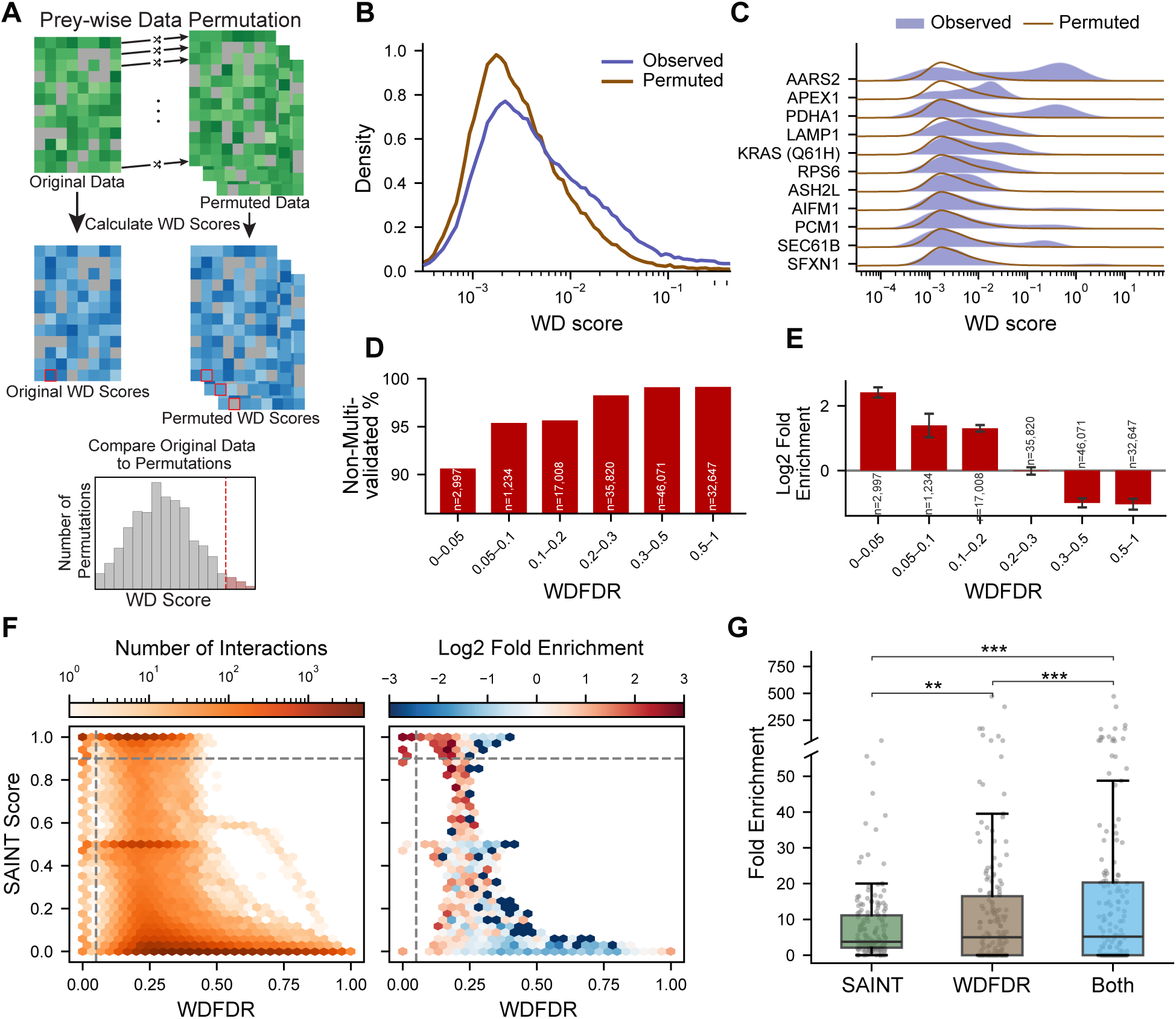
Development and evaluation of a permutation-based FDR for the WD-score. **A)** For each prey, abundance values are shuffled across experiments, with each permuted dataset scored independently. P-values are the fraction of 1000 permutations where the permuted WD-score exceeds the observed score. P-values are Benjamini-Hochberg adjusted to yield WDFDR. **B)** Distributions of observed (purple) and permuted (brown) WD-scores, shown as the fraction of interactions per decade of WD-score. **C)** Kernel density estimates of observed WD-score for example baits (purple) with the permuted WD-score distribution of the full dataset (brown) overlaid. Each curve is scaled to a peak height of 1. **D)** The rate of non-multivalidated PPIs (a proxy for false discoveries) decreases with decreasing WDFDR. Bars represent WDFDR bins of bait-prey interactions. **E)** Enrichment of multivalidated PPIs increases with decreasing WDFDR. Bars represent WDFDR bins of bait-prey interactions. Error bars are 95% Wilson score confidence intervals. **F)** Left: density of all bait-prey pairs in SAINT Score vs. WDFDR space. Color represents log-scaled counts. Dashed lines indicate cutoffs of SAINT Score *≥* 0.9 and WDFDR *≤* 0.05. Right: the same space with cells colored by log_2_ fold enrichment of multivalidated interactions relative to the dataset baseline. Cells with fewer than 50 pairs are not shown. **G)** Per-bait fold enrichment of multivalidated interactions when filtering on SAINT (SAINT Score *≥* 0.9, BFDR *≤* 0.05), WDFDR (*≤* 0.05), or both, relative to each bait’s overall multivalidated rate. Baits that retain no multivalidated preys after filtering are plotted at 0. Filtering jointly on SAINT and WDFDR yields the highest enrichment of known interactions. Comparisons are made with paired Wilcoxon signed-rank tests, Bonferroni corrected for three comparisons: ** p < 0.01, *** p < 0.001.

WDFDR thresholding yields larger networks than thresholding on a fixed WD-score of 1.0 (Figure S1D, S1E), and we expect the distribution of network sizes for biological networks to be log-normal.^51^ To validate that WDFDR thresholding yields a reasonable distribution of network sizes, we used quantile-quantile analysis to test whether WDFDR-thresholded networks fit this expected distribution. When thresholding on both WD-score (95th percentile) and WDFDR (*≤* 0.05), the network sizes fit this expected distribution (*R*^2^ = 0.985) as well as or better than networks created by thresholding on the 95th percentile WD-score (*R*^2^ = 0.981) and SAINT Score (SAINT Score *≥* 0.9 and BFDR *≤* 0.05, *R*^2^ = 0.974) (Figure S1F).

### SAINT and WD-Score Provide Complementary Evidence for Interactions

SAINT and WDFDR identify different high-confidence bait-prey pairs, with only 12% of SAINT-passing pairs also passing a 0.05 WDFDR cutoff (Figure 3F, Table S3). Conversely, 28% of pairs passing WDFDR *≤* 0.05 fail the SAINT filter (median SAINT Score 0.48), yet these pairs remain 2.5-fold enriched for known interactions (Figure 3F, Table S3). We found that there is utility in independently thresholding datasets on both WDFDR and the SAINT Score. We visualized this using a density map of all interactions in the HCM dataset, with SAINT Score *≥* 0.9 and WDFDR *≤* 0.05 cutoffs shown (Figure 3F, left). Each score rescues multivalidated pairs the other would discard. Local enrichment of multivalidated interactions over a dataset-wide baseline shows that pairs with WDFDR *≤* 0.05 were enriched for known interactions at every SAINT Score, and interactions with a SAINT Score *≥* 0.9 were generally enriched across WDFDR values up to *∼*0.2 (Figure 3F, right). Filtering on SAINT or WDFDR alone yielded a median 3.8- or 5.0-fold enrichment of multivalidated interactions over each bait’s unfiltered baseline, respectively (Figure 3G, left and center). Filtering on both scores yielded a similar 5.2-fold median enrichment, but when compared bait-by-bait, significantly increased enrichment over either filter alone (paired Wilcoxon signed-rank test, Bonferroni-corrected p = 5.6 *×* 10*^−^*^5^ vs. SAINT and p = 3.9 *×* 10*^−^*^8^ vs. WDFDR; Figure 3G, right). This highlights how these two orthogonal scores complement each other to yield small, information-rich proximity networks.

### Increased Sensitivity from Prey-specific Imputation Yields Biologically Consistent Proximity Networks: A Case Study on PCM1

Downstream analysis of proximity data involves identifying previously described complexes and functional annotations enriched in lists of proximal proteins. We hypothesized that increased sensitivity provided by prey-specific imputation would improve the detection of enriched protein complexes, GO terms, and protein domains.

As a case study, we highlight the bait pericentriolar material 1 (PCM1) from the HCM dataset. PCM1 is involved in the assembly and function of the centrosome, as well as biogenesis of cilia.^52–55^ Standard SAINT scoring yielded 45 proteins passing SAINT Score *≥* 0.9 and BFDR *≤* 0.05, including 13 multivalidated interactions from BioGRID (Figure 4A). This non-imputed network includes the bona fide centrosomal and centriolar satellite proteins CEP350, CEP131, and OFD1, as well as CCDC138, which is associated with the centrosome and flagella/cilia function. Scoring the same data with prey-specific imputation expanded the network to 89 interactors with 21 being multivalidated (Figure 4B, 4C). This expanded list retains all the original hits, plus additional well-characterized centrosomal proteins (including CEP295, CEP63, CEP164, CEP128, CEP89, ODF2, CNTLN, and CDK5RAP2). This expanded network also identifies four CORUM complexes with three or more subunits (Figure 4C). The distal appendage and centriolar complexes are added by imputation, joining the HAUS augmin-like and distal centriole complexes found with default scoring. The recovery of organized multi-subunit modules supports the biological specificity of the imputed scoring approach and is consistent with PCM1’s established role in centrosomal and ciliary component trafficking.

**Figure 4:**
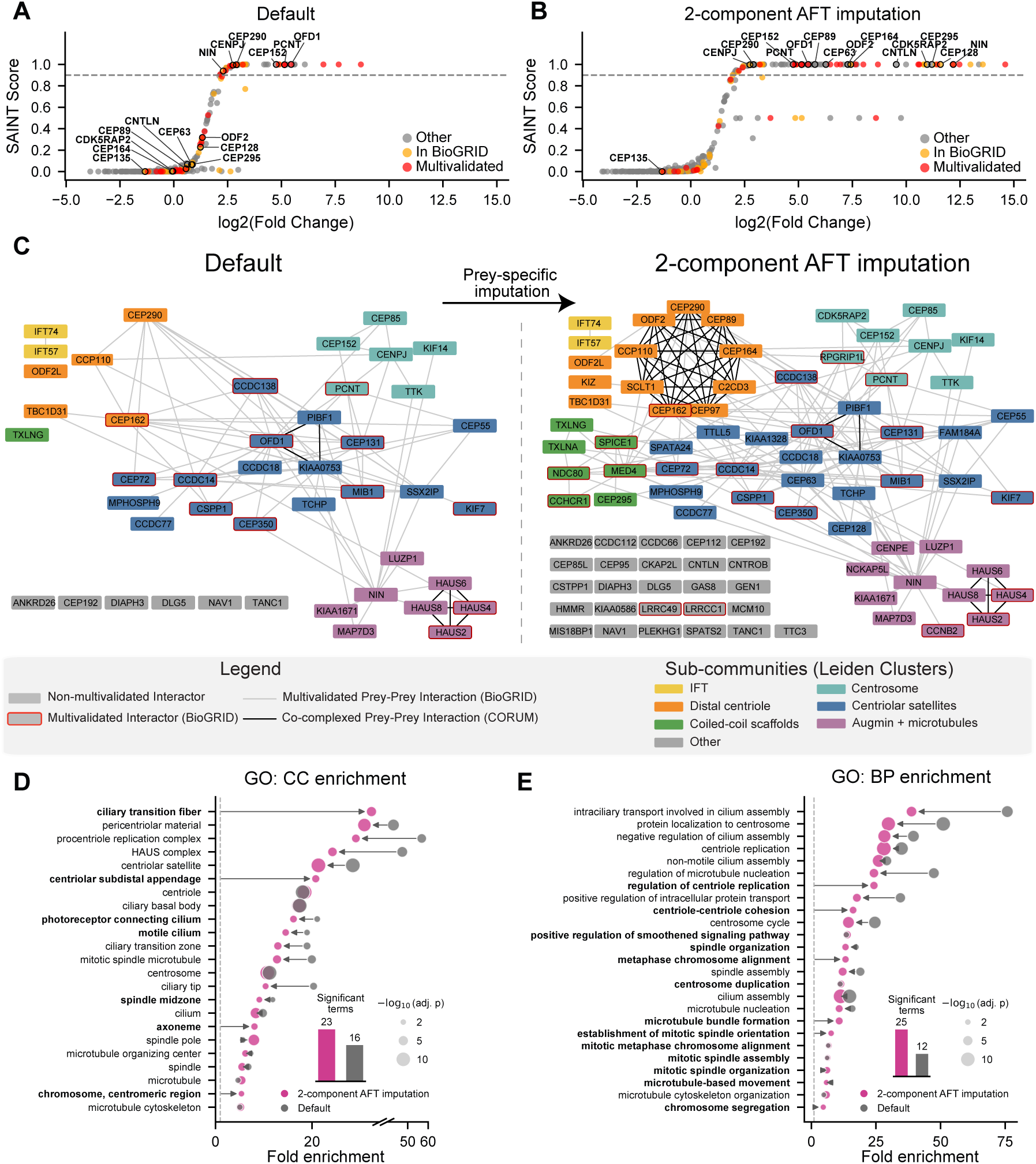
Case study of PCM1 highlights the benefit of prey-specific imputation. **A–B)** SAINT Score vs. log_2_ fold change for PCM1 preys scored with default **(A)** and 2-component AFT imputation **(B)**. Dashed lines mark SAINT Score = 0.9. Colors show known-interaction status (multivalidated, red; in BioGRID, orange; not in BioGRID, gray). Selected centrosomal proteins are labeled. **C)** Networks of PCM1 preys passing the SAINT filter (SAINT Score *≥* 0.9, BFDR *≤* 0.05) with default (left) and 2-component AFT imputation (right). Nodes are colored by Leiden sub-community. Red borders mark multivalidated interactors of PCM1. Gray edges are multivalidated BioGRID prey-prey interactions (all physical evidence), and black edges connect preys co-complexed in CORUM. **D–E)** Enrichment of GO cellular component **(D)** and biological process **(E)** terms among PCM1 preys passing the SAINT filter with default (gray) or 2-component AFT imputation (pink). Arrows run from default to 2-component AFT imputation. Dot size is proportional to *−* log_10_(adjusted p). Bold terms are significant (adjusted p *≤* 0.05, *≥* 3 preys) only with 2-component AFT imputation. Insets show the number of significant terms for each method.

To evaluate the effect of imputation on downstream analysis, we compared results of GO enrichment analyses for PCM1 interactors with default (non-imputed) and 2-component AFT imputation (Table S4). At an FDR cutoff of 0.05, the default network identified the expected centrosome and centriolar satellite terms. However, 2-component AFT imputation increased the number of significantly enriched GO cellular component terms from 16 to 23 and resolved functionally distinct terms including subcompartments such as centriolar subdistal appendage, mitotic structures such as the centromere, and cilia-related terms such as axoneme, ciliary transition fiber, and motile cilium (Figure 4D). The same trend continued with biological process GO terms, increasing the number of significant hits from 12 to 25 and recovering relevant processes for PCM1, including regulation of centriole replication, mitotic spindle organization, and centrosome duplication (Figure 4E). The recovery of additional GO terms comes partly from additional interactors passing SAINT thresholding but also from increased statistical power from larger networks yielding smaller p-values.

### Prey-specific Imputation and Independent SAINT/WDFDR Thresholding Resolve Canonical Effector Signaling: A Case Study on KRAS

Many biologically relevant proximity interactions are low-abundance, transient signaling events, which are most likely to fall below default scoring thresholds. To test whether prey-specific imputation improves detection in this regime, we examined the small GTPase KRAS. KRAS signals through a membrane-proximal signaling hub with sub-stoichiometric and dynamically recruited effector proteins. The HCM dataset contains two KRAS baits: KRAS Q61H and KRAS target, which contains only the membrane-targeting tail of KRAS. With default SAINT scoring and nominal thresholds (SAINT Score *≥* 0.9, BFDR *≤* 0.05), RAF1 was the only canonical RAS effector to pass for KRAS Q61H. Most known downstream RAS effectors fell below the scoring threshold (Figure 5A, Figure S2A). Scoring the same data with 2-component AFT imputation and identical thresholding recovered a more expansive network and the core architecture of RAS signaling (Figure 5A, Figure S2B). Recovered interactions included the RAF kinases ARAF and BRAF, the mTORC2 components RICTOR and MAPKAP1, the PI3K regulatory subunit PIK3R1, the kinases LYN, YES1 and ABL2, and the RAS regulators DAB2IP, SPRY2, LZTR1, and PIK3CA. Two-component AFT imputation also recovered additional membrane-proximal signaling proteins, including EGFR, PIP5K1A, and CTNNB1. Distribution fits for these proteins show that they are low abundance, with observed intensities concentrated at the upper tail of each prey’s modeled distribution (Figure S2C). Imputation also yielded signaling-related GO terms not found with default scoring, including TORC2 complex, positive regulation of peptidyl-serine phosphorylation, and TORC2 signaling (Figure S2D, S2E).

**Figure 5:**
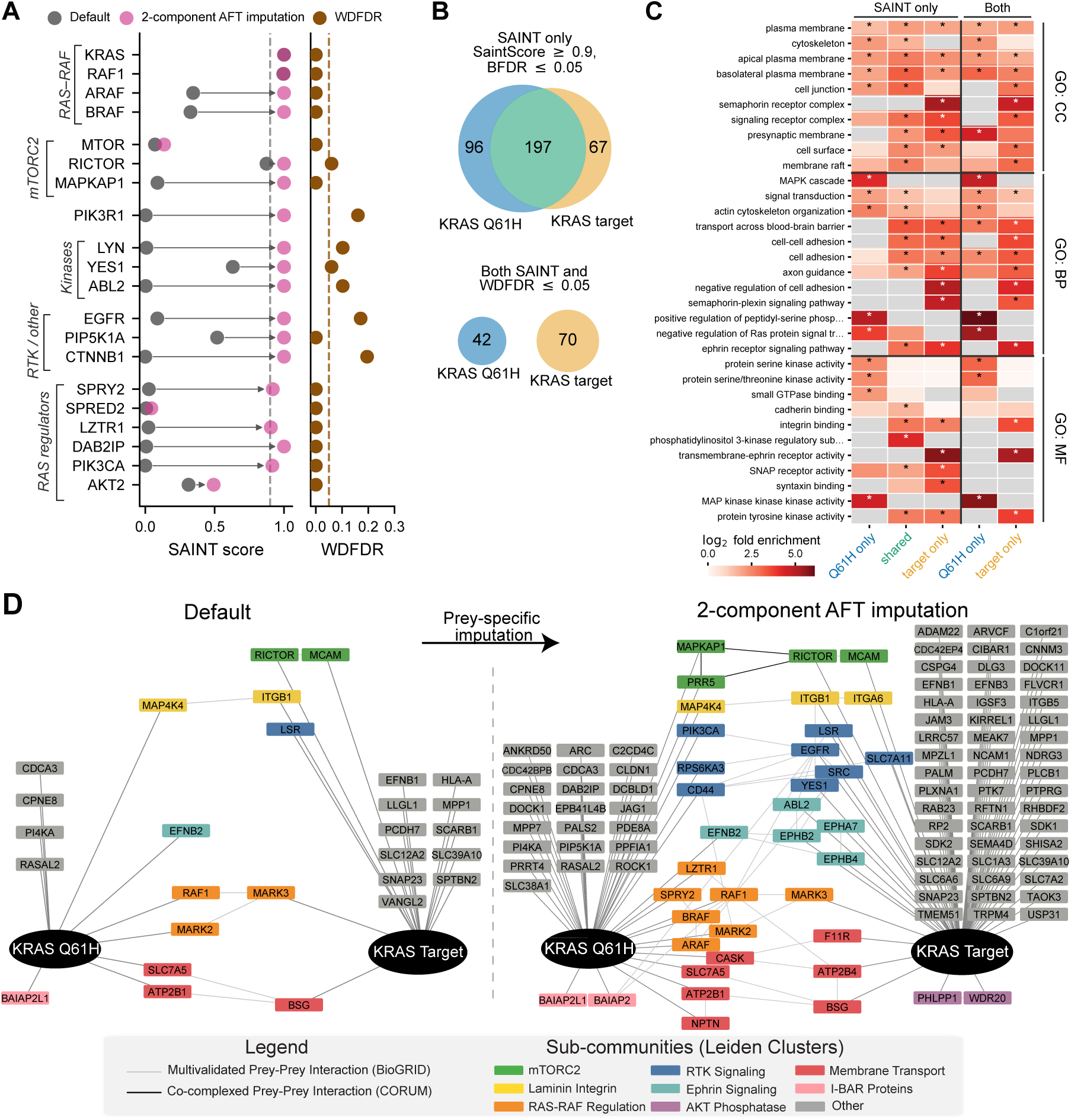
Prey-specific imputation and independent SAINT/WDFDR thresholding separate full-length KRAS Q61H and KRAS membrane-targeting tail constructs. **A)** SAINT Score with KRAS Q61H for curated KRAS pathway proteins, grouped by module, scored with default (gray) and 2-component AFT imputation (pink). The dashed line marks the threshold SAINT Score = 0.9. The right column shows each protein’s WDFDR with KRAS Q61H, with the dashed line marking WDFDR = 0.05. **B)** Overlap of preys for KRAS Q61H and KRAS target scored with 2-component AFT imputation. Top: preys passing the SAINT filter (SAINT Score *≥* 0.9, BFDR *≤* 0.05). Bottom: preys passing SAINT and WDFDR *≤* 0.05 (Both). **C)** Enrichment heatmap of GO cellular component, biological process, and molecular function terms for each section of the Venn diagrams in B. Shown are the three most significant terms per ontology per column. Asterisks mark adjusted p < 0.05. Gray cells were not tested (less than two preys for the term). **D)** Networks of preys passing the ‘Both’ thresholding scheme with KRAS Q61H or KRAS target, scored with default (left) or 2-component AFT imputation (right). Nodes are colored by Leiden sub-community. Gray prey-prey edges are multivalidated BioGRID interactions (all physical evidence), and black edges are co-complex relationships from CORUM.

With 2-component AFT imputation, SAINT alone poorly separates the two constructs. Of the 293 KRAS Q61H preys, 197 also passed with KRAS target (Figure 5B, top). These shared preys were enriched for general plasma membrane, cell junction, and adhesion terms (Figure 5C), consistent with the shared localization of the two constructs. The WD-score, by contrast, is computed against all baits in the dataset and accentuates differences between these baits. For KRAS Q61H, the WDFDR *≤* 0.05 filter reduced the 293 preys passing SAINT to 42 and increased the multivalidated fraction from 2% to 17% (Figure S3A, S3B). Filtering on both SAINT and WDFDR *≤* 0.05 splits the preys into non-overlapping sets of 42 KRAS Q61H and 70 KRAS target preys (Figure 5B, bottom; Figure S3C). Q61H-specific preys were enriched for RAS effector signaling, including MAPK cascade, positive regulation of peptidyl-serine phosphorylation, negative regulation of RAS protein signal transduction, and protein serine kinase activity. KRAS target-specific preys were enriched for ephrin receptor signaling, cell-cell adhesion, axon guidance, integrin binding, and transmembrane-ephrin receptor activity (Figure 5C). This separation is shown in the ‘Both’ networks (Figure 5D). KRAS Q61H is linked to RAF1, ARAF, BRAF, the RAS regulators SPRY2, LZTR1, DAB2IP, RASAL2, and PIK3CA, as well as the mTORC2 subunits MAPKAP1 and PRR5. The KRAS target bait is connected to the ephrin receptors EPHA7, EPHB2, and EPHB4, integrins ITGB1 and ITGA6, and the kinases EGFR, SRC, YES1, and ABL2. Imputation makes this contrast visible. With default scoring, the ‘Both’ networks contain only 12 and 17 preys with fewer well-defined modules (Figure 5D, left).

Several effectors in Figure 5A pass SAINT with both constructs but have WDFDR > 0.05 with KRAS Q61H (including RICTOR, PIK3R1, EGFR, YES1, ABL2; Figure S3C). As a result, these are either assigned to KRAS target or are excluded from the ‘Both’ network. In this case, the ‘Both’ partitioned network reports which construct labels a prey more strongly, allowing for more effective comparison of the constructs. However, complex membership is better interpreted from the more expansive SAINT network. For example, mTORC2 is split between the constructs in Figure 5D.

### Dataset Size and Controls Affect Prey-specific Imputation and WDFDR

To determine how these methods behave in smaller experiments, we scored subsets of the HCM dataset with varied numbers of baits or controls (Supplementary Methods S7). Total processing time with 2-component AFT was *∼*9 minutes on a single CPU for the full dataset (Figure S4A). Default SAINT results did not depend on dataset size, whereas AFT-imputed results depended on the number of baits scored together, with median agreement with the full dataset exceeding a Jaccard index of 0.8 at *∼*24 baits (Figure S4B).

In experimental designs with one to eight baits, SAINT Score AUC with either AFT model was within 0.03 of default (Figure S4C). The AFT models recalled about as many multivalidated interactions as default SAINT with 2–4 controls and more from 8 controls on (Figure S4D). In these small designs, more preys passed WDFDR alone, with high recall that declined as controls were added (Figure S4D, S4E).

### User-friendly Analysis of Proximity Networks in the ProxiMate GUI

There are limited user-friendly software tools available for analyzing proximity labeling data. Existing tools handle scoring, annotation, and visualization,^30,56^ including pipelines that couple SAINT scoring to downstream enrichment and network analysis.^57,58^ However, none combine SAINT and CompPASS scoring with prey-specific imputation and FDR control for both scores alongside these downstream analyses. We designed the ProxiMate GUI to simplify scoring and analysis of proximity labeling data by combining common analysis tools into a single interface (Figure 6). ProxiMate can be downloaded and run locally in three simple steps by installing Docker, running the ProxiMate container, and pointing a browser to the exposed port. The ProxiMate GUI enables users to parse both DDA and DIA data from common search engines including Pioneer,^59^ MaxQuant,^39^ DIA-NN,^60^ and FragPipe,^61^ as well as SAINT- and MSstats^62^-formatted data.

**Figure 6:**
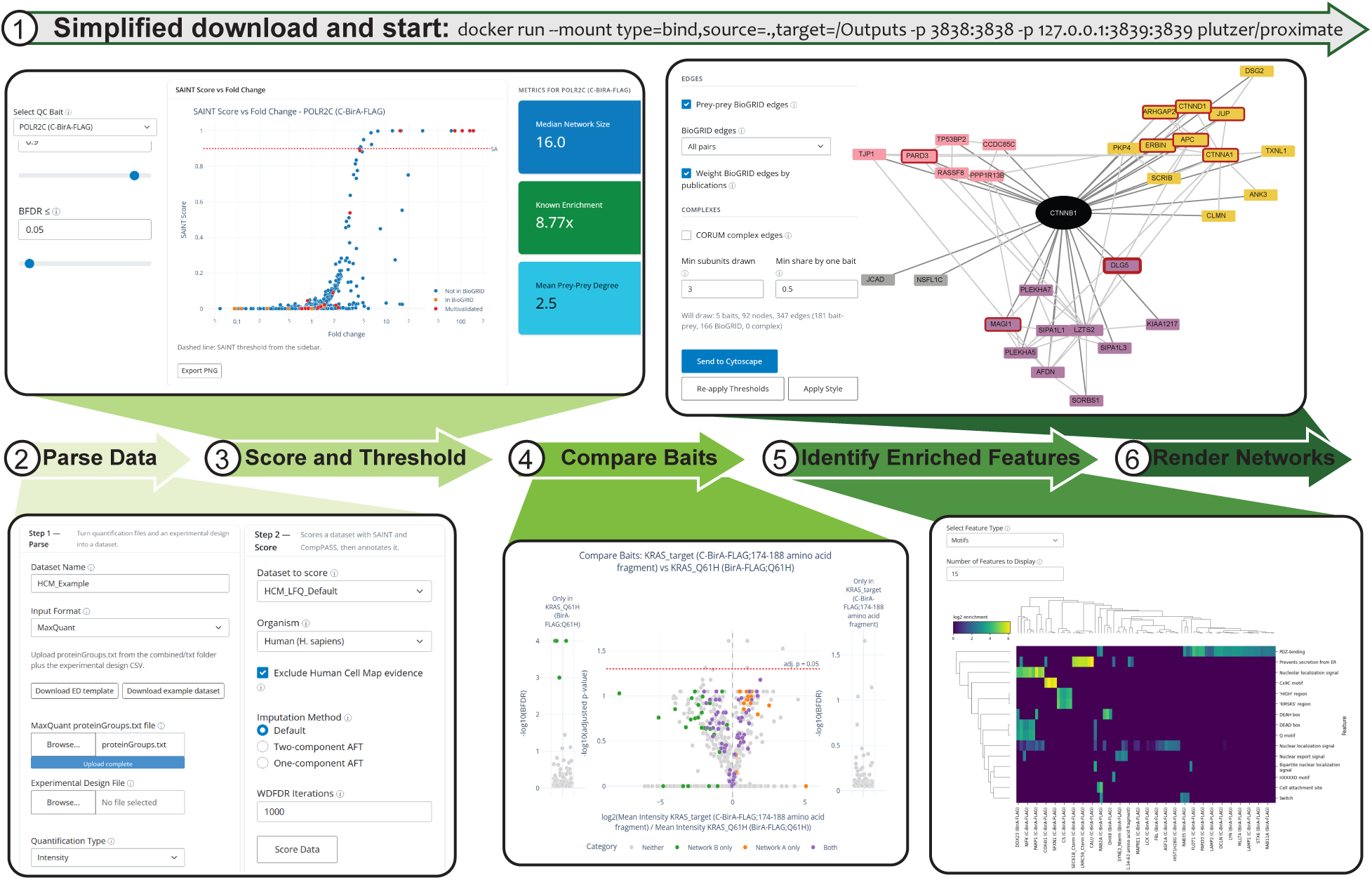
Analyzing proximity labeling data in the ProxiMate GUI. ProxiMate is distributed as a Docker image, simplifying installation and startup of the GUI. Screenshots of the ProxiMate GUI for parsing, scoring and thresholding with quality-control metrics, bait comparison, feature enrichment analysis, and network rendering in Cytoscape.

Parsed data can be scored with SAINT and/or CompPASS with a variety of parameters including prey-specific imputation for SAINT scores and permutation-based FDR for CompPASS. AFT imputation is available for intensity data; spectral count data are scored with SAINTexpress-spc using SAINT’s default imputation scheme. For experimental designs where groups of baits need to be scored separately, an optional Group column in the experimental design is used to run SAINT independently on each group and recompute BFDR across groups. Parsed and scored data can be visualized with interactive principal component analysis and scatter plots. The data can also be summarized with quality-control metrics such as median network size and enrichment of known interactions, which update as the user changes thresholds. Notably, multiple datasets can be loaded and scored simultaneously, allowing users to optimize different parameters and thresholds for positive controls.

The GUI also has tools to perform and visualize enrichment analysis results, as well as a network comparison tool to identify differences in the interaction networks between baits. Annotations are supported for human, mouse, and yeast data. HPA and CORUM annotations are limited to human data. Filtered networks can be sent directly into a Cytoscape^63^ session with BioGRID and CORUM annotations. A variety of tools for community clustering, recoloring, refining, and saving network layouts enable users to rapidly produce high-quality network visualizations like those found in this manuscript. For advanced users, ProxiMate can be run in pipeline mode using a shell script distributed with the container. ProxiMate also supports agent-based workflows through a local MCP server, which allows AI clients to parse, score, manage, and query datasets and to control network selections, layouts, and styles in Cytoscape. All MCP operations take thresholds as explicit arguments and are logged so that agent-driven analyses are fully reproducible.

## Discussion

Proximity labeling experiments produce many missing values, which are often informative: a prey that is detected with a bait but missing from controls is likely to be preferentially labeled by the bait. Joint modeling of protein intensity and missingness can be an effective strategy for imputing protein intensities for downstream analysis. We show that prey-specific imputation using the AFT model expands hits from proximity labeling experiments in a manner consistent with the expected biology. This suggests that applying AFT-based prey imputation to interaction scoring helps preserve the presence/absence signal that is lost with global imputation. Using the Human Cell Map dataset as a benchmark, we find that AFT-based prey imputation expands networks and increases recall of previously known interactions. Hits added by this approach are enriched for known interactions, recapitulate known protein complexes, and contain enriched gene sets consistent with the bait’s biology. The expanded networks are less enriched for multivalidated interactions than the default networks (Table 1), suggesting a tradeoff between sensitivity and specificity. However, the multivalidated label is an incomplete ground truth, particularly with proximity labeling evidence removed, so added hits counted as false positives may be true proximal proteins and the loss of specificity is likely smaller than it appears. Our method for imputation relies on a diversity of samples and an accurate estimate of a protein-specific LOD. Datasets with fewer samples or highly similar samples can bias both the estimated LOD and the fit of the protein’s estimated distribution. AFT-imputed results agreed with the full dataset when *∼*24 or more baits were scored together, and the AFT models recalled more multivalidated interactions than default SAINT from 8 controls on (Figure S4B, S4D). Increasing the number of controls and samples can improve the accuracy of these estimates, leading to more reliable results. Therefore, we recommend that AFT imputation be applied to datasets with *≥* 24 baits and *≥* 8 controls, and that small experimental designs include as many controls as practical.

Other studies have demonstrated the effectiveness of the AFT model for imputing peptide intensities.^62^ Here, we show that the same strategy can be applied to protein intensities and protein identifications. Proximity labeling data are particularly well-suited for this approach because non-random (MNAR) missing values play a key role in data missingness when protein IDs vary considerably between runs. The usefulness of AFT-based imputation on proximity labeling data indicates that this imputation approach could apply more broadly to a variety of MS-based experimental methods where presence/absence of identifications carries biologically relevant information. Imputation is one of two families of methods that address MS missingness: imputation of missing values—most notably using the AFT model, which uses both censored (missing) data as well as observed data to estimate intensity distributions^35,62^—and likelihood-based modeling of the probability of detection, which treats missingness as informative within a statistical model rather than filling in values.^64^ While we used imputation to fit with SAINT’s existing mixture model, various other works argue that the alternative approach—direct modeling of detection probability—can outperform imputation.^64,65^

The permutation-based FDR addresses a practical limitation of the WD-score. By integrating a prey’s intensity, specificity across baits, and reproducibility across replicates, the WD-score quantifies the effect size of an interaction but provides no underlying probability model. This makes it difficult to calibrate a significance threshold for the WD-score. In practice, this means users must choose WD-score cutoffs heuristically or by reference to known positives. However, because the WD-score distribution varies substantially across baits (Figure S1A), the same threshold may not apply uniformly to all baits. By generating an empirical null distribution of WD-scores with permutation, we obtain a p-value and Benjamini-Hochberg-corrected q-value (WDFDR) that are calibrated within a given dataset. This places WD-score thresholding on the same footing as the BFDR available for SAINT and allows independent filtering on both scores. SAINT models a prey’s intensity against designated controls, whereas the WD-score captures its specificity and reproducibility against all baits in the dataset. Filtering jointly on SAINT and WDFDR yielded smaller, information-dense networks with significantly higher per-bait enrichment of known interactions than either score alone (Figure 3G). We therefore recommend independent filtering on both scores for multi-bait datasets.

A limitation of this approach is that it relies on a stable, reasonable null distribution of WD-scores. A stable null requires *∼*1000 permutations where each permutation requires re-scoring the full dataset, which may be computationally intensive for larger datasets with thousands of runs. Additionally, the WD-score and the permutation model assume a sufficiently large and diverse dataset. In designs of one to eight baits, more preys passed the WDFDR alone than the SAINT filter (Figure S4E). For this reason, the WD-score and WDFDR are best suited to multi-bait interactome studies rather than smaller, more focused experiments.

In practical applications, the easily downloadable and user-friendly ProxiMate software will lower barriers to SAINT scoring and provide rigorous quality control for proximity proteomics data analysis. Downstream analysis tools streamline the discovery of functional modules and enriched spatial and biological features in proximity data. Integrated thresholding on SAINT and WDFDR within a single interface gives users a route to compact, high-confidence networks without hand-tuned cutoffs. Identification of low-abundance and transient interactors will increase the depth of proximity labeling datasets and enhance the analysis of signaling and regulatory processes governed by this class of interactors.

## Author Contributions

I.B.P. and D.P.B. contributed equally to this work. I.B.P.: conceptualization, methodology, software, formal analysis, visualization, writing – original draft, writing – review and editing. D.P.B.: conceptualization, methodology, writing – review and editing. R.W.: software. E.M.W.: writing – review and editing. D.G.: conceptualization, software, writing – review and editing. M.B.M.: conceptualization, supervision, funding acquisition, writing – review and editing. All authors have given approval to the final version of the manuscript.

## Supporting Information

Table S1: Experimental Design for the Human Cell Map scoring reanalysis Table S2: Bait-prey scores for each of the three Human Cell Map scoring runs Table S3: Per-bait summaries of scoring benchmark

Table S4: GO term enrichment results

## Acknowledgments

We thank Olga Vitek for helpful discussion and feedback regarding the censored-likelihood formulation. We thank Ilah Bok and Elizabeth Thoenen for testing the ProxiMate GUI and providing feedback on usability. We acknowledge the Washington University Research Infrastructure Services (RIS) group at Washington University in St. Louis for providing computational resources and services needed to generate the research results delivered within this paper. URL: https://ris.wustl.edu

This work was supported by the National Institutes of Health under award numbers U24DK116204, R01CA290809, P30DK020579, R01CA298329 (M.B.M.), and 1F31CA290947 (I.B.P.).

## Data Availability Statement

Raw mass spectrometry data for the reanalysis in this study were originally deposited by Go et al. and are available from MassIVE with accessions MSV000084359 (PXD015530) and MSV000084360 (PXD015531). MaxQuant search results and a ProxiMate session zip from the reanalysis in this study have been deposited to MassIVE under accession RMSV000000722.1 (doi.org/10.25345/C5JM23X18). Database releases used for annotation and analysis are specified in the methods section.

## Code Availability

ProxiMate is open source and available at github.com/plutzer/proximate under the MIT license; bundled third-party components, including SAINTexpress (GPL-3.0), retain their own licenses as listed in the repository. The version used for this manuscript (v0.6.0) is archived on Zenodo at doi.org/10.5281/zenodo.24403621. Docker images are distributed via Docker Hub at plutzer/proximate or via GitHub Container Registry at ghcr.io/plutzer/proximate. All code, documentation and tutorials are available on GitHub.

