## Supplemental Methods for "ProxiMate: A sensitive and user-friendly tool for statistical scoring of proximity labeling mass spectrometry data"

[†]Contributed equally
*Corresponding author: Email: bmajor@wustl.edu


#### Supplementary Methods

##### S1. Human Cell Map benchmark runs

Protein groups output from MaxQuant were parsed with ProxiMate using LFQ intensities. ProxiMate filters reverse hits, potential contaminants, and proteins identified only by site as described in S8. The experimental design (Table S1) comprised 191 bait proteins, each with two biological replicates (382 runs), and 86 control runs. All runs were scored with SAINTexpress within ProxiMate using default settings (-L 1000), and with CompPASS using 1000 permutations for WDFDR (seed 0). Three scoring runs were compared: SAINTexpress with default global imputation (Default), and SAINTexpress supplied with protein-specific imputed control intensities using a 1-component or 2-component AFT model (1-component and 2-component AFT imputation). For both AFT imputation models, the dataset median per-prey standard deviation was used as the lower bound on $\sigma$ for preys observed in fewer than four runs. Benchmark scoring used ProxiMate v0.6.0.

##### S2. Calculation of limit of detection, $c_i$

When calculating the protein-specific limit of detection $c_i$, the minimum observed intensity for that prey is used, excluding self-interactions. To account for cases in which a prey is only observed as a self-interaction, or at a high intensity for a single bait, the limit is defined as the minimum observed intensity capped at the $95^{th}$ percentile of all prey minima. This cap prevents implausibly high limits of detection in cases where a protein is identified at high abundance with a single bait.

##### S3. Optimization of AFT-model parameters

Optimization was performed independently for each prey using `scipy.optimize.minimize`. A Nelder–Mead optimizer with a tolerance of $10^{-3}$ minimized the negative log-likelihood over $\mu$ and $\sigma$, the mean and standard deviation of a log-normal distribution. These parameters were initialized to the mean and standard deviation of the prey's observed $\log_{10}$ intensities, with $\sigma$ defaulting to 0.5 if degenerate. Bounds were placed on both parameters to reduce compute time. For $\mu$, the lower bound was the dataset-wide minimum $\log_{10}$ intensity minus five times the dataset-wide standard deviation of $\log_{10}$ intensities, and the upper bound was the $\log_{10}$ of the $99^{th}$ percentile of the per-prey mean intensities. For $\sigma$, the lower bound was the $1^{st}$ percentile of the per-prey standard deviations of $\log_{10}$ intensities, and the upper bound was three times the lower bound plus three times the prey's own observed standard deviation. Because $\sigma$ estimates were often unreliable when a prey was detected in few samples, we added a parameter, `min_obs`, that raised the lower bound on $\sigma$ for preys detected in fewer than `min_obs` samples. For these preys, the lower bound on $\sigma$ was the median per-prey standard deviation of $\log_{10}$ intensities, computed across all preys with at least `min_obs` nonzero values. After optimization, a fit was considered unreliable if the fitted $\mu$ or $\sigma$ fell more than three standard deviations from the across-prey mean. For these preys, SAINT's global imputed value was used instead.

#### S4. Custom fork of SAINTexpress

Minimal edits to the SAINTexpress 3.6.3 source code were made to modify the program to accept prey-specific imputed values. Both the original version of SAINTexpress and the custom modified version are available on GitHub and wrapped into distributed Docker images.

Briefly, the `model_data` member `t` was widened to a vector (one value per prey), and the prey class was modified to store an imputed value. The parser for prey files already had functionality to use a third prey-file column (for prey length) but was unused by SAINTexpress. This field was repurposed for the `imputedMu` parameter. The single global `t` was replaced by each prey's `imputedMu`, falling back to the original global mean when the value is missing or zero. Each downstream use of `t` was then indexed per prey. This prey-specific imputed value was forwarded to the SAINT model, and the output was modified to include the imputed value in the output table. The custom SAINTexpress code applies the same z-score transformation used for observed intensities to each imputed $\mu$.

#### S5. WD-score and permutation-based WDFDR

**WD-score.** For each prey $i$ in experiment $j$ (replicates pooled, control groups treated as one experiment), let $\bar{x}_{ij}$ be the mean intensity across replicates and $p_{ij}$ be the number of replicates where the prey was detected. Let $n$ be the total number of experiments, with $f_i$ of those experiments containing prey $i$. Let $\mu_i$ and $s_i$ be the mean and standard deviation of prey $i$'s intensity across all experiments. The WD-score is

$$\mathrm{WD}_{ij} = \sqrt{\bar{x}_{ij} \cdot \left[\left(\frac{s_i}{\mu_i}\right) \cdot \left(\frac{n}{f_i}\right)\right]^{p_{ij}}} \tag{S1}$$

Following Sowa et al.,[1] WD-scores are normalized by the $98^{th}$ percentile of all nonzero WD values in the dataset, so that $\mathrm{WD} = 1$ corresponds to the $98^{th}$ percentile.

**Permutation null and WDFDR.** To build a null distribution that preserves each prey's intensity distribution and detection frequency, each prey's values (including zeros) were permuted across experiments. WD-scores were then recomputed for each permuted bait-prey cell. By default, this is repeated for $B = 1000$ iterations. The empirical p-value for each observed bait-prey pair is the fraction of permutations where the permuted WD-score exceeds the observed WD-score. P-values for all observations were adjusted together with the Benjamini-Hochberg procedure to yield WDFDR. Because WDFDR depends only on the raw intensity matrix, it is identical across the default and AFT-imputed SAINT runs. Interactions were considered significant at WDFDR $\leq 0.05$.

#### S6. Benchmark metrics and statistics

**Filters.** Unless stated otherwise, the SAINT filter is SAINT Score $\geq 0.9$ and BFDR $\leq 0.05$. For WDFDR, the nominal cutoff is WDFDR $\leq 0.05$. Filtering on “Both” requires both sets of filters. Self-interactions (where the prey has the same identifier as the bait) were retained in dataset-wide benchmarks and enrichment analyses, but not counted in PCM1 network sizes.

**Known interactions.** Bait-prey pairs are labeled as multivalidated when the pair is supported by the BioGRID multivalidated physical dataset after removal of Proximity Label-MS evidence (Materials and Methods).

**Recall and enrichment (Table 1, Figure 3G).** Multivalidated recall is defined as the number of multivalidated bait-prey pairs passing a filter divided by the total number of multivalidated pairs in the dataset (pooled when the analysis includes multiple baits). Enrichment in Table 1 is pooled over all baits: the multivalidated fraction among pairs passing a set of thresholds divided by the multivalidated fraction among all detected pairs. Per-bait enrichment (Figure 3G) is calculated by dividing the multivalidated fraction passing a set of thresholds by the multivalidated fraction among all that bait's detected preys. Baits with no passing preys or no multivalidated preys in BioGRID were excluded. Added hits enrichment is the pooled enrichment metric computed only for pairs that pass a filter with AFT imputation but not with default using the same filter.

**Statistical tests.** Per-bait enrichments between filters (Figure 3G) were compared with two-sided Wilcoxon signed-rank tests on baits common to both filters, Bonferroni-corrected for the three comparisons.

**Q-Q analyses.** Q-Q analyses were used to evaluate how well an observed distribution of p-values (Figure S1B) or network sizes (Figure S1F) fits the expected distribution (uniform or log-normal, respectively). Agreement between observed and expected quantiles was evaluated using the coefficient of determination ($R^2$) relative to the identity line ($y = x$):

$$R^2 = 1 - \frac{\sum(\text{observed} - \text{expected})^2}{\sum(\text{observed} - \text{mean observed})^2} \tag{S2}$$

For Figure S1F, network sizes were $\log_2$-transformed and z-scored before comparison with standard normal quantiles. Baits with no passing preys were omitted.

**Enrichment analysis (Figure 4, Figure 5C, Figure S2).** Foreground preys were defined as those passing the filter, with all preys detected in a run used as background. Terms present in fewer than five background or two foreground preys were not tested. P-values were Benjamini-Hochberg-adjusted within each bait and ontology. Dot plots show terms with adjusted $p < 0.05$ and at least three foreground preys with either method shown in the plot.

#### S7. Dataset size and control number subsampling (Figure S4)

**Bait number subsets.** To evaluate to what degree ProxiMate's scoring depends on dataset size, we re-scored subsets of the HCM dataset (Figure S4) in two experimental arms. In the first arm, random subsets of 12 to 191 baits (both replicates of each bait) were scored together with all 86 controls. Twelve baits (KRAS_Q61H, KRAS_target, PCM1, RPS6, AARS2, APEX1, PDHA1, SEC61B_Cterm, LAMP1, ASH2L, AIFM1, and SFXN1) were included in all subsets so there were consistent baits for comparison. The remaining 179 baits were added in nested random draws. For each draw, baits were shuffled once and a subset of $n - 12$ baits was added, so that larger subsets contained each bait in the smaller subsets from the same draw. Subsets of 16 to 48 baits were drawn three times, 64 baits twice, and 128, 160, and 191 baits once.

ProxiMate was run in pipeline mode with a fixed CompPASS permutation seed for each of the imputation strategies (default, 1-component AFT, 2-component AFT). Scoring jobs ran on the WashU RIS Compute1 platform, each with one CPU slot and 4 GB of memory, on Intel Xeon Gold 6242 (2.8 GHz) nodes. To assess stability, each bait's set of SAINT-passing preys in a subset was compared with the same bait's set in the full 191-bait run using the Jaccard index.

**Control number subsets.** In the second arm, we evaluated smaller experimental designs (1, 2, 4, or 8 baits) scored against a variable number of controls (2, 4, 8, 12, 24, 48, or 86 controls). Each combination received five random draws without replacement (using both replicates of each bait) for a total of 140 subsets. To keep these subsets similar, draws were made from a pool of 12 baits that had at least 20 multivalidated interactions in BioGRID (PRPF8, PARP1, PCM1, HNRNPA1, CBX3, PDHA1, SQSTM1, RPN1, LMNA, MAPRE1, CTNNB1, and ACTB). Control runs were drawn from the 86 available runs such that each subset with four or more controls contained three BirA-FLAG replicates, which is the minimum required for the 2-component AFT model. Subsets with two controls contained two BirA-FLAG replicates and were scored without the 2-component AFT model. All other subsets were scored with all three imputation schemes (default, 1-component AFT, 2-component AFT).

**Runtime and stability.** Total processing time for 2-component AFT imputation increased from $\sim$100 seconds for 12 baits to $\sim$9 minutes for the full dataset (Figure S4A). 2-component AFT imputation roughly doubled the scoring time relative to default for smaller datasets, and increased scoring time roughly 30% for the full dataset. Because each prey's limit of detection and fitted distribution are estimated from all runs in the dataset, we expect SAINT scores for these imputed models to partially depend on dataset size. Default SAINT results were nearly independent of dataset size (median Jaccard $\geq 0.95$). AFT-imputed results depended on the number of baits scored together (median Jaccard $\sim$0.75 at 12 baits), exceeding 0.8 at $\sim$24 baits (Figure S4B).

**Dependence on number of controls.** SAINT Score AUC for multivalidated interactions increased over the first 8 (AFT) to 24 (default) controls and then leveled off. Both AFT imputation methods stayed within 0.03 of default at each control number (Figure S4C). With very few controls (2–4), the AFT models recalled roughly as many multivalidated interactions as default SAINT, and recalled more from 8 controls on (Figure S4D). The number of passing preys fell between 2 and 8 controls but remained comparable from 8 controls on (Figure S4E). WDFDR on its own passed more preys in these small datasets with high recall that declined as controls were added. This is consistent with the WD-score's reliance on large diverse sets of baits to estimate prey specificity.

Together, these results support the recommendation that AFT imputation be applied to datasets with $\geq 24$ baits and $\geq 8$ controls, that WDFDR be used only with multi-bait datasets, and that small or focused experiments include as many controls as practical.

#### S8. ProxiMate software

**Distribution and interfaces.** ProxiMate is distributed as a Docker image (`plutzer/proximate` on Docker Hub; `ghcr.io/plutzer/proximate` on GitHub Container Registry). The image combines Python 3.12, SAINTexpress 3.6.3 unmodified and custom builds (Supplementary Methods S4), GOGO semantic similarity Perl scripts, and annotation databases for human, mouse, and yeast proteomes. A single container process serves a Shiny for Python-based graphical user interface (GUI, port 3838) and a Model Context Protocol (MCP) server (port 3839). A command-line pipeline, `run_pipeline.sh`, runs the parse, score, and annotate stages non-interactively.

**Inputs and experimental design.** Supported inputs are listed below. The experimental-design file is a CSV with columns `Experiment Name`, `Type` (T for bait, C for control), `Bait`, `Replicate`, and `Bait ID` (UniProt accession—used for self-interactions and BioGRID matching). Optionally, a `Group` column is used for experimental designs where groups of baits are scored separately. In these designs, SAINT is run per group, and BFDR is recomputed across groups.

| Software | File | Quantities |
| --- | --- | --- |
| MaxQuant | `proteinGroups.txt` | Intensity, LFQ, MS/MS count |
| FragPipe | `combined_protein.tsv` | Intensity, MaxLFQ, spectral count |
| DIA-NN | `report.pg_matrix.tsv` | Intensity |
| Pioneer | `protein_groups_wide.tsv` | Intensity |
| MSstats | `ProteinLevelData.csv` | Summarized $\log_2$ intensity |
| SAINT | `bait.txt`, `prey.txt`, `interaction.txt` | Intensity, LFQ, or spectral count |

**Preprocessing.** ProxiMate converts DIA-NN, Pioneer, FragPipe, and MSstats outputs into a MaxQuant-style `proteinGroups` table. Each table then goes through a parser that keeps quantification columns for runs named in the experimental design. Reverse and decoy hits, proteins identified only by site, contaminants, and proteins detected only in control runs are removed. Abundances are converted to linear intensity and shaped into SAINT-format and CompPASS input files.

**Scoring.** Spectral count data are scored with SAINTexpress-spc and intensity data with SAINTexpress-int. For intensity data, users choose default SAINT or 1-component or 2-component AFT imputation. AFT imputation is not available for spectral count data—SAINT was originally designed for spectral counts, and its built-in imputation mode is well optimized for that data type. AFT options are the minimum observations for a prey-specific $\sigma$ (default 4) and, for the 2-component AFT model, how $\pi$ is estimated: either a replicate-weighted average across control baits with $\geq 3$ replicates (default), or a single designated control bait. CompPASS WD, Z, and entropy scores are computed for every run. WDFDR is computed with a user-specified number of permutations (default 1000) and seed (Supplementary Methods S5).

**Annotation and feature enrichment.** Scored interactions are annotated with BioGRID (both all physical and multivalidated), UniProt, Human Protein Atlas (HPA), CORUM, and GO cellular component semantic similarity (GOGO). Human, mouse, and yeast are supported for all annotations except HPA and CORUM (human-only databases). An optional BioGRID variant excludes Proximity Label-MS evidence, which includes the Human Cell Map,[2] so that benchmarks used in this manuscript omit this evidence. Feature enrichment tests for over-representation of GO (CC/BP/MF) terms, UniProt motifs, regions, repeats, compositional bias, and domains (Materials and Methods).

**GUI workflow.** The interface is organized into six tabs that walk the user through an analysis workflow:

- Data & Scoring: Session management, data parsing and scoring.
- Quality Control: Experiment and prey PCA, SAINT vs. Fold Change plots, network metrics, and filterable interaction tables.
- Feature Enrichment: Interface to test enrichment of annotations and visualize enrichment of features across baits.
- Compare Baits: A dedicated tab for comparing baits, a commonly used experimental design. Contains a volcano plot and a set comparison of two baits with custom thresholds.
- Cytoscape: Live network export via CyREST with style presets, BioGRID prey-prey and CORUM edges, smart selection tools, network clustering tools, and the ability to save network layouts.
- Export: Customizable output tables with presets including SAINT format, annotated scores (default for pipeline mode, contains all columns), Cytoscape edge tables, gene lists for Enrichr/STRING/g:Profiler, and ProHits-viz input.

Threshold controls (SAINT, BFDR, WD, WDFDR) and presets for combined filtering (SAINT, WDFDR, Both) are shared across tabs in a sidebar. Multiple datasets can be held in a session and switched between so that users can compare scoring approaches and experimental designs.

**Agent access via MCP.** The MCP server exposes five tools (`search_tools`, `get_tool_details`, `call_tool`, `get_gui_documentation`, `view_network`). The `call_tool` tool wraps 35 operations in four modes (read, sandbox, dataset, and Cytoscape). Read and sandbox operations have no effect on the GUI or ProxiMate container and are for information retrieval. Dataset operations allow the agent to parse, load, or score datasets, which modifies the GUI state. Cytoscape operations allow the agent to read selections, make selections, and modify network layouts and styles in Cytoscape. Each operation takes thresholds as explicit arguments and is logged so agent-driven analyses are as reproducible as GUI or command-line runs.

**Outputs.** Each run writes the SAINT input/output files, intermediate CompPASS results, imputed parameters, and the main annotated scores table (`annotated_scores.csv`). A `run.json` provenance file records the ProxiMate version, package versions, database information, parameters, input checksums, output row counts, SAINT binary and command, and warnings/errors.

### Supplementary Figures

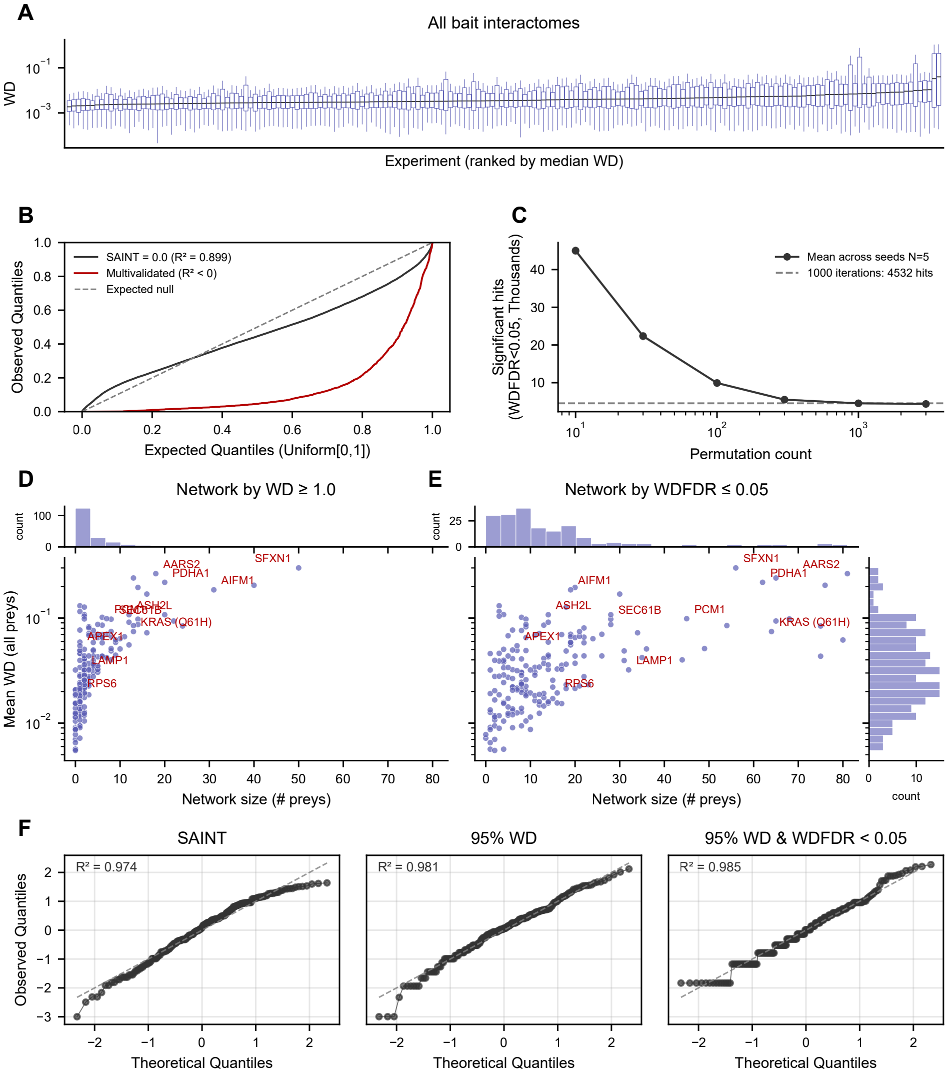


Figure S1: Distribution, calibration, and convergence of the permutation-based WDFDR. **A)** Box and whisker plots showing WD-score distributions for each bait experiment, ranked by median WD-score. Boxes show the interquartile range and whiskers extend to $1.5\times$ the interquartile range. Outliers not shown. **B)** Quantile-quantile plot of WD permutation p-values against the uniform distribution. Bait-prey pairs in black have SAINT Score = 0 (n = 29,578), representing pairs with very low probability of interaction. Red shows BioGRID multivalidated pairs (n = 2,381), representing true interactions. $R^2$ is computed about the identity line (see Supplementary Methods S6). P-values of low probability pairs approximate the uniform null ($R^2 = 0.899$). Multivalidated pairs, by contrast, are strongly skewed toward low p-values ($R^2 < 0$). **C)** Number of bait-prey interactions with WDFDR $\leq 0.05$ at different numbers of permutations for five random seeds and their average (black). The dashed line marks the mean at 1000 permutations. **D–E)** Mean WD-score vs. network size when the bait networks are filtered at WD $\geq 1.0$ **(D)** or WDFDR $\leq 0.05$ **(E)**, with marginal histograms. **F)** Normal quantile-quantile plots of $\log_2$ network sizes for all baits, using SAINT filter (2-component AFT imputation, left), WD above a dataset-wide $95^{th}$ percentile (middle), or the $95^{th}$ percentile WD filter combined with WDFDR $\leq 0.05$ (right). Baits with no passing preys are omitted.

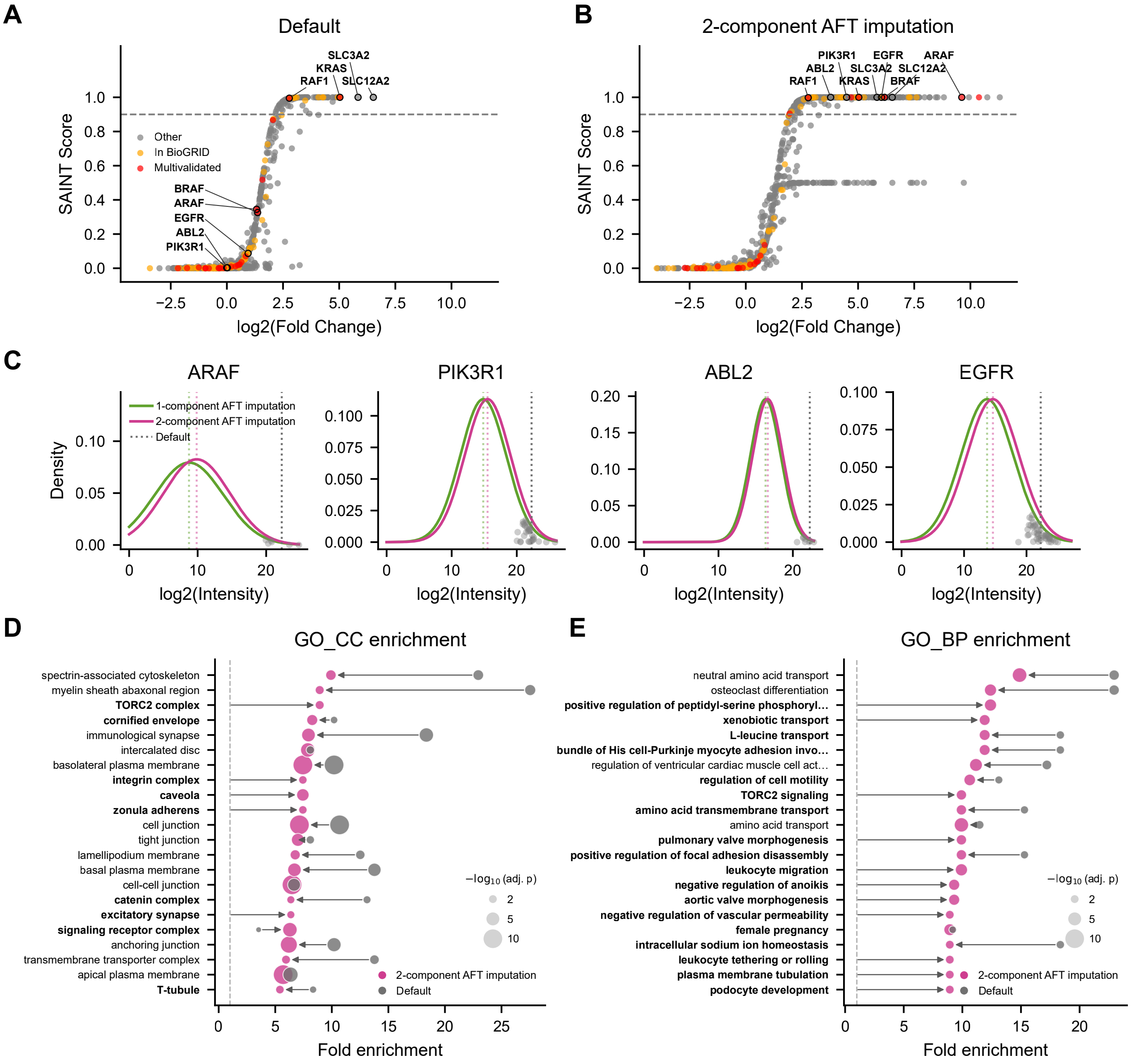



Figure S2: 2-component AFT imputation recovers low-abundance KRAS effectors and signaling-related GO terms. **A–B)** SAINT Score vs. $\log_2$ fold change for KRAS Q61H preys scored with default **(A)** and 2-component AFT imputation **(B)**. Dashed lines mark SAINT Score $= 0.9$. Colors highlight known-interaction status (multivalidated, red; in BioGRID, orange; not in BioGRID, gray). **C)** Fitted intensity distributions based on the 1-component (green) or 2-component (pink) imputation models for representative KRAS effectors (ARAF, PIK3R1, ABL2, EGFR). Gray points are observed $\log_2$ intensities. Colored dotted lines mark each model's imputed mean. The gray dotted line marks default SAINT's global imputed value. **D–E)** Enrichment of GO cellular component **(D)** and biological process **(E)** terms among KRAS Q61H preys passing a SAINT filter (SAINT Score $\geq 0.9$, BFDR $\leq 0.05$) with default (gray) or 2-component AFT imputation (pink). Dot size is proportional to $-\log_{10}$(adjusted p). Bold terms are significant (adjusted p $\leq 0.05$, $\geq 3$ preys) only with 2-component AFT imputation. The top 22 terms are shown, sorted by fold enrichment with the 2-component AFT imputation model.

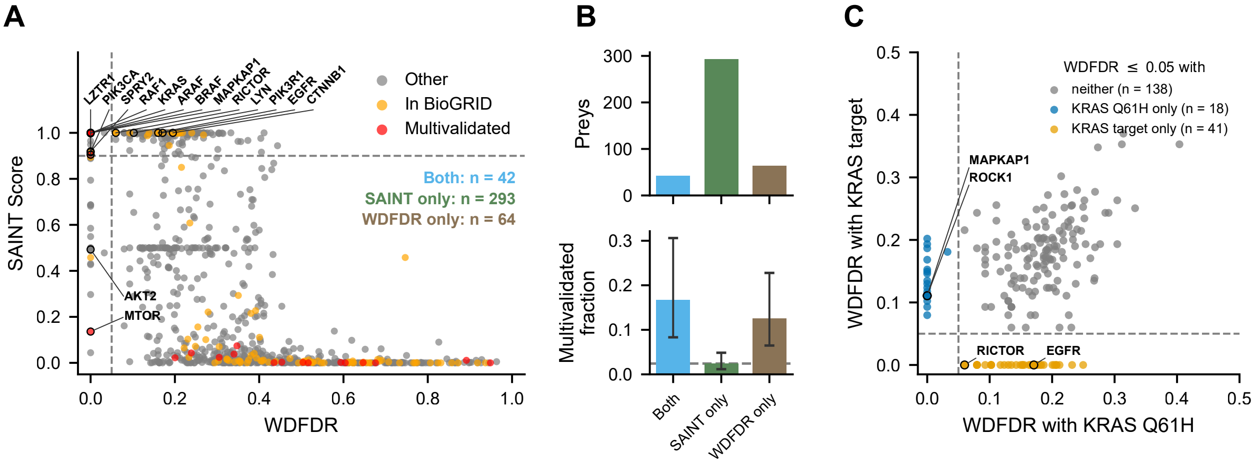


Figure S3: Independent SAINT and WDFDR filtering of the KRAS Q61H proximity network. **A)** SAINT Score vs. WDFDR for all KRAS Q61H preys scored with 2-component AFT imputation. Dashed lines mark SAINT Score = 0.9 and WDFDR = 0.05 thresholds. Preys are colored by BioGRID status (multivalidated, red; in BioGRID, orange; not in BioGRID, gray). Selected RAS effectors and regulators shown in Figure 5A are annotated. Counts are shown for preys passing the SAINT-only filter (SAINT Score $\geq 0.9$, BFDR $\leq 0.05$, n = 293), the WDFDR-only filter (WDFDR $\leq 0.05$, n = 64), and both (n = 42). **B)** The number of preys passing each filter (left) and the fraction of those that are multivalidated (right). Error bars are 95% Wilson score intervals. The dashed line is the multivalidated fraction among all KRAS Q61H preys with no thresholding. **C)** For the 197 preys passing the SAINT filter with both KRAS Q61H and KRAS membrane-targeting tail (KRAS target), WDFDR with KRAS Q61H (x-axis) is plotted against the WDFDR with KRAS target (y-axis). Dashed lines indicate WDFDR = 0.05 cutoffs. Of the shared preys, 138 pass WDFDR with neither construct, 18 only with KRAS Q61H, and 41 only with KRAS target.

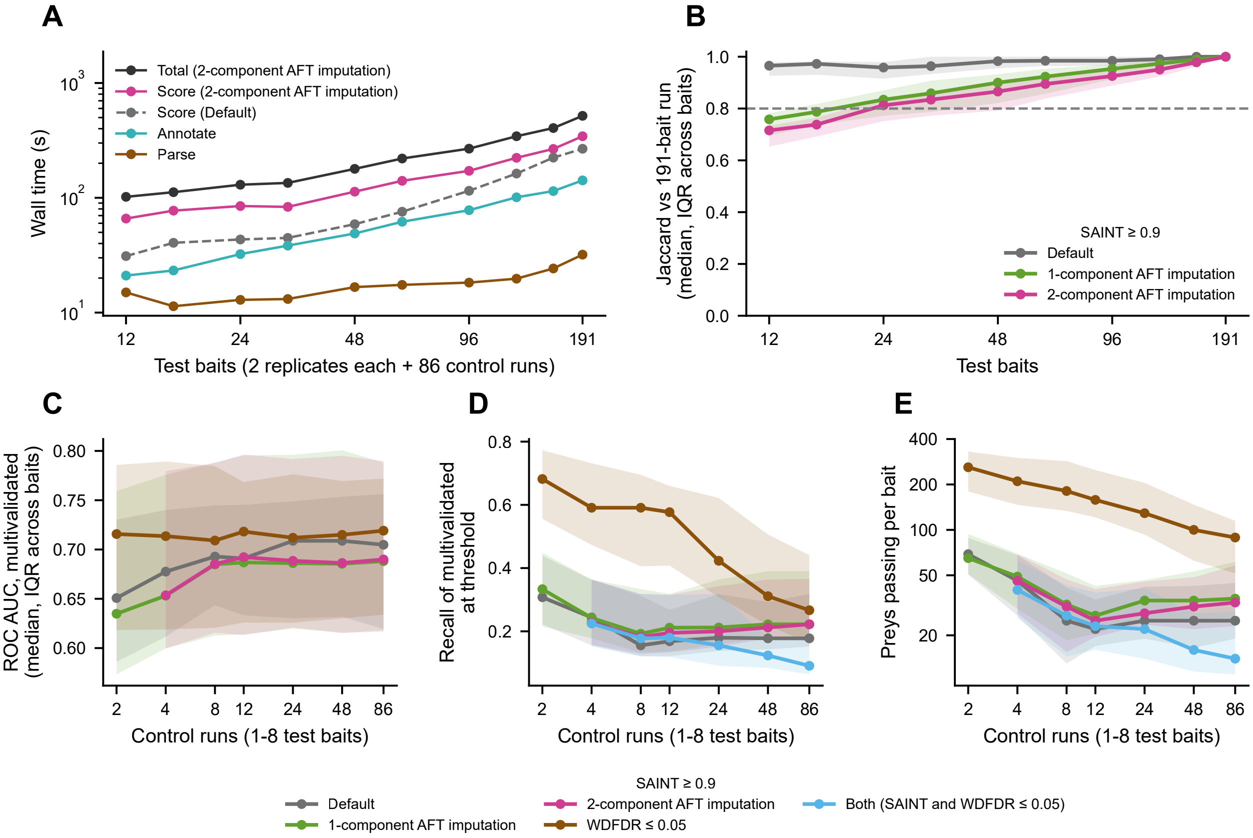



Figure S4: Runtime, stability and control-number dependence of ProxiMate scoring. **A)** Wall time of each processing stage vs. the number of test baits (using all 86 control runs). **B)** Agreement of each bait's set of SAINT-passing preys (SAINT Score $\geq 0.9$, BFDR $\leq 0.05$) with the same bait in the full 191-bait run. Lines represent the Jaccard index median across baits and replicate draws. The band shows the interquartile range across baits/draws. The dashed line marks Jaccard $= 0.8$. **C–E)** Scoring of 1–8 test baits against 2–86 control runs, five draws each (see Supplementary Methods S7). Shown are the ROC AUC of SAINT Score (or WD-score for WDFDR line) for multivalidated interactions **(C)**, multivalidated recall at the threshold **(D)**, and preys passing per bait **(E)**. Lines show the median, and bands show the interquartile range pooled across baits and draws. 2-component AFT imputation is not shown at 2 control runs since it requires at least three replicates of the reference control (see Supplementary Methods S7).
